# 160 million years of Y chromosome evolution in lizards

**DOI:** 10.64898/2026.12.23.776356

**Authors:** Mariela Tenorio, Cristian Hernández-Herrera, Liz A. Alfaro-Juantorena, Tonatiuh Ramírez-Reyes, Elizabeth Davalos-Dehullu, Araxi O. Urrutia, Anamaria Necsulea, Deyanira Pérez-Morales, Diego Cortez

**Author notes:** **Corresponding author:** D.C.

## Abstract

Y chromosomes have been characterized in detail almost exclusively in mammals, where they show massive gene loss, repeat accumulation, and large palindromes carrying testis-expressed ampliconic gene families. Whether these features are general outcomes of Y degeneration remains unclear, because no reptilian Y chromosome has been analyzed at comparable resolution. We used PacBio HiFi reads to assemble the Y chromosomes of two pleurodont lizards, *Anolis carolinensis* and *Urosaurus nigricauda*, which share a 160-million-year-old XX/XY system. Both Y chromosomes are very small (1.1 and 2.0 Mb), lack a pseudoautosomal region, and consist of ∼80% repeats, mainly satellite DNA and LINEs. They have lost 93–97% of the ancestral gene content and retain 23 and 12 genes, most of which are single-copy and expressed at lower levels than their X gametologs. As in mammals, the surviving genes include broadly expressed regulators of translation and protein turnover and testis-biased genes, a few of them acquired from autosomes. In contrast to mammals, the pleurodont Y chromosomes lack large palindromes and ampliconic gene families. Only *RPL6-Y* and *UBE2L3-Y* are shared by the Y chromosomes of four pleurodont species; they form the oldest stratum, and phylogenetic analyses suggest that they stopped recombining with the X before pleurodonts and acrodonts split. Because *RPL6-Y* has the largest *d*_S_ values and is preferentially expressed in embryos, it fits with the expected patterns of the sex-determining gene.

**Significance:** The Y chromosome has been studied in detail mostly in mammals, so it is unclear which of its features are general. We assembled the Y chromosomes of two lizards that share a sex chromosome system as old as that of mammals. As in mammals, these Y chromosomes are tiny, rich in repeats, and retain few genes, but they lack the large palindromes and amplified gene families typical of mammalian Y chromosomes. Our work shows which outcomes of Y chromosome degeneration are common features of these sex chromosomes across distantly related groups.

## Introduction

The classical model of sex chromosome evolution proposes that they originate from a pair of autosomes (i.e., proto-sex chromosomes), one of which acquired a sex-determining gene (Charlesworth 1996; Bachtrog 2013). Selection then favored the linkage of sexually antagonistic alleles to the nascent sex-determining locus, and recombination between the proto-sex chromosomes is progressively suppressed, often through chromosomal rearrangements such as inversions (Rice 1987; Saunders and Muyle 2024). Once recombination ceases, the Y chromosome is transmitted as a single non-recombining unit, and the reduced efficacy of selection drives massive gene loss, accumulation of deleterious mutations, and enrichment of repetitive sequences, including transposable elements and DNA satellites, which can be structured into large palindromic and ampliconic regions (Charlesworth and Charlesworth 2000; Skaletsky et al. 2003).

The therian (marsupials and placental mammals) XX/XY system originated roughly 180 million years ago, when the ancestral proto-sex chromosomes acquired *SRY*, a gene derived from *SOX3*, whereas monotremes carry an independently evolved system of multiple X and Y chromosomes that originated roughly 175 million years ago, in which *AMH* appears to be the sex-determining gene (Veyrunes et al. 2008; Kashimada and Koopman 2010; Cortez et al. 2014; Shearwin-Whyatt et al. 2025). Recombination suppression between the X and Y chromosomes proceeded stepwise, generating evolutionary strata of increasing age (Lahn and Page 1999; Cortez et al. 2014). Of the several hundred genes present on the ancestral proto-sex chromosomes, approximately 16 gametologs are conserved across multiple species (Bellott et al. 2014; Cortez et al. 2014; Martínez-Pacheco et al. 2020). Gene loss on the Y seems to have followed rapid decay accompanied by long periods of stasis (Hughes et al. 2012). Detailed analyses of eutherian Y chromosomes further show that the highly conserved X/Y gametologs are broadly expressed, dosage-sensitive regulators of transcription, translation, and chromatin state (Bellott et al. 2014; Cortez et al. 2014). For example, *KDM5D* and *UTY* act in chromatin and gene regulation, *ZFY* functions as a transcription factor, and *DDX3Y* participates in RNA metabolism and protein synthesis, in addition to its role in the maintenance of male germ cells (Bellott et al. 2014; Deschepper 2020; Venkataramanan et al. 2021; Lavorando et al. 2024; Akiyama et al. 2026). Understanding which genes persist, why they persist, and how they are organized within a non-recombining and highly repetitive sequence context is a central question in sex chromosome biology.

Y chromosomes also harbor several recently arrived genes, through translocation, transposition, or retrotransposition (Saxena et al. 1996; Yu et al. 2008). Multicopy, testis-specific families such as *DAZ*, *CDY*, *VCY*, and *BPY2* are associated with testicular function, germ-cell development, and spermatogenesis (Colaco and Modi 2018; Subrini and Turner 2021), and deletions of the ampliconic regions that contain them can cause male infertility (Vogt et al. 1996; Repping et al. 2002).

Studies have documented the accumulation of satellite DNA and transposable elements, including LINEs, SINEs, and LTR retroelements on the mammalian Y chromosome (Cechova et al. 2020; Makova et al 2024). Sequencing and assembly of the human Y revealed that much of its euchromatin is organized into massive palindromes and ampliconic repeats with identities above 99%, maintained by intrachromosomal gene conversion, which provides a mechanism for purging deleterious mutations in the absence of interchromosomal recombination (Skaletsky et al. 2003; Rozen et al. 2003). The recent publication of a telomere-to-telomere human assembly for the Y has extended this picture to the previously unresolved heterochromatic region Yq12 and its arrays of the *DYZ1* and *DYZ2* satellite repeats (Rhie et al. 2023; Hallast et al. 2023). Moreover, comparative assemblies across great apes show that Y chromosome size, pseudoautosomal region (PAR) lengths, repeat repertoires, and ampliconic content diverge far more rapidly than the rest of the genome (Zhou et al. 2023b; Makova et al. 2024). Together, these results indicate that the Y is one of the most structurally dynamic regions of the mammalian genome.

In non-avian reptiles, the Y chromosome has received far less attention than in mammals (Pinto et al. 2023; Uno and Matsubara 2024). Squamates are a fascinating system to study sex chromosomes because XX/XY systems have arisen repeatedly and at very different times. For instance, pleurodont lizards share an XX/XY system at least 160 My old (Marin et al. 2017), whose presence has been confirmed across 92 species (Altmanová et al. 2026), with a replacement by a different and younger XX/XY pair in Corytophanidae (Acosta et al. 2019; Nielsen et al. 2019). Skinks have retained the same XX/XY system for at least 85 My (Cornejo-Páramo et al. 2020; Kostmann et al. 2021), and XX/XY systems have also been reported in cordylids (Leitão et al. 2023), dibamids (Rovatsos et al. 2022), eublepharid geckos (Pensabene et al. 2020; Keating et al. 2022), chelid and kinosternid turtles (Mazzoleni et al. 2020; Bista et al. 2024), and in boas and pythons (Gamble et al. 2017), where recent sampling suggests that snakes may have been ancestrally XY with multiple subsequent transitions (Pšenička et al. 2025). Across 19 gecko genomes, sex chromosomes originated independently from 16 ancestral chromosomes, with ancestral gene content predicting whether an XY or a ZW system evolved (Zhou et al. 2026).

The level of Y degeneration varies across reptile clades, with a Y in skinks that is poorly differentiated from the X (Kostmann et al. 2021), whereas the pleurodont Y has degenerated almost completely, triggering the evolution of full dosage compensation through male-specific H4K16 hyperacetylation (Marin et al. 2017) mediated by the lncRNA *MAYEX* (Tenorio et al. 2024), although the more common compensation mechanism in many reptiles seems to operate on a gene-by-gene basis (Rovatsos and Kratochvíl 2021; Zhu et al. 2022). Finally, Y/autosome fusions have repeatedly generated neo-Y chromosomes in anoles, *Sceloporus*, and *Coleonyx* geckos (Lisachov et al. 2021, 2023; Geneva et al. 2022; Falvey et al. 2026) adding many megabases of sequences to the sex chromosomes.

The structure and detailed content of genes and repeats remain almost entirely uncharacterized in reptiles, relying on indirect evidence from RNA-seq data, genomic coverage, or RADseq approaches (Saunders and Muyle 2024). Information is limited to a few Y-specific markers (Dissanayake et al. 2020), gametolog inventories (Marin et al. 2017; Acosta et al; 2019; Cornejo-Páramo et al. 2020), flow-sorted chromosome pools (Kichigin et al. 2016; Lisachov et al. 2019), and a small number of long-read assemblies that incidentally contain the Y (Dodge et al. 2025; Falvey et al. 2026). No reptilian Y has been characterized at the level of resolution of the mammalian Y chromosomes, and the key features of the mammalian Y that make it so distinctive, such as the palindromic and ampliconic high-order structures, have never been tested in a different amniote with an XX/XY system. Here, we used PacBio HiFi reads to assemble the Y chromosomes of *Anolis carolinensis* and *Urosaurus nigricauda* (*U. nigricauda*, also referred to as *U. nigricaudus*). *Anolis carolinensis* (green anole) is a diurnal, arboreal lizard native to the southeastern United States that has served as a reptilian model system in studies of reproductive behavior, neural anatomy, and hormonal regulation and one of the first reference gnome in reptiles (Alföldi et al. 2011). *U. nigricauda* (black-tailed brush lizard) is a small and scansorial phrynosomatid lizard found from southern California to Baja California Sur, that served as a useful system for biogeographic and speciation (Davalos-Dehullu et al. 2026). In this study we characterized the architecture, gene and repeat content, and evolutionary trajectories in pleurodonts, as well as their possible origin through the emergence of *RPL6* and *UBE2L3* as the first genes that stopped recombination with the X.

## Results

### Assemblies of Y Chromosomes and Content of Repeated Sequences

We assembled the Y chromosome of *A. carolinensis* (family Dactyloidae, order Squamata) and that of *U. nigricauda* (family Phrynosomatidae, order Squamata), which diverged ∼80 million years ago (Ma; age estimate from TimeTree; Kumar et al. 2022). Both Y chromosomes are small: the Y in *A. carolinensis* has 1,144,394 bp (Fig. 1) and the Y from *U. nigricauda* has 2,037,850 bp (Fig. 2); by comparison the human Y chromosome is 62 Mb long (Rhie et al. 2023). Neither species has a PAR on its Y chromosome (Figs. 1–2); thus, the reconstructed parts correspond to the male-specific region of the Y.

**Figure 1.**
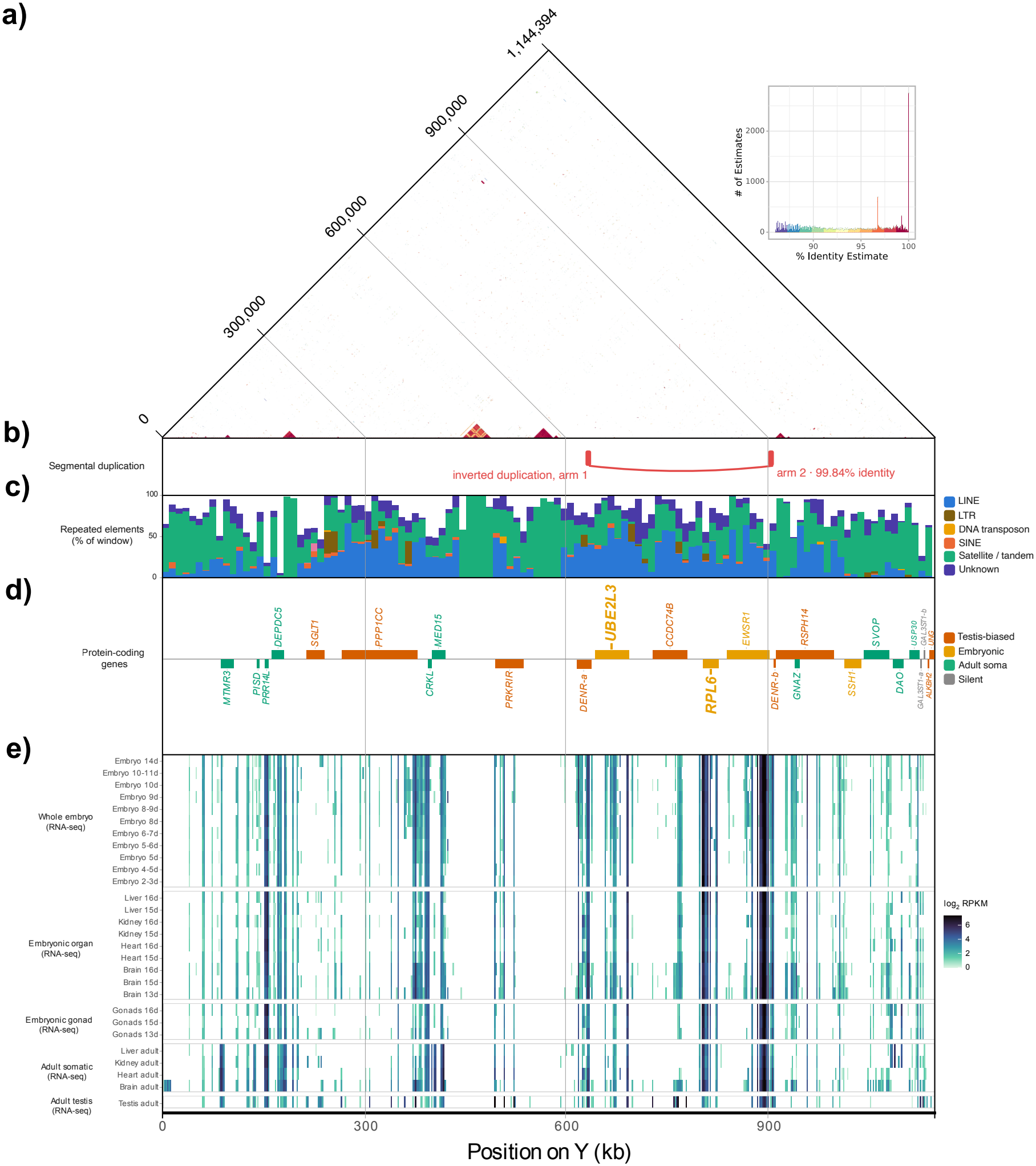
The Y chromosome of *Anolis carolinensis*. **a)** Conservation of repetitive regions based on ModDotPlot analysis. Red and orange dots indicate higher identity, whereas yellow, green, and blue indicate lower conservation; see the histogram at the top of the figure for further details on conservation versus frequency. **b)** Position and percent identity of the segmental duplication. **c)** Histogram showing the composition of repetitive elements in 10 kb windows. The color code for the different types of repetitive elements is shown to the right of the panel. **d)** Position and expression specificity of the 23 protein-coding genes. The color code for the different expression specificities is shown to the right of the panel. **e)** Expression levels in 2 kb windows for embryonic and adult tissues.

**Figure 2.**
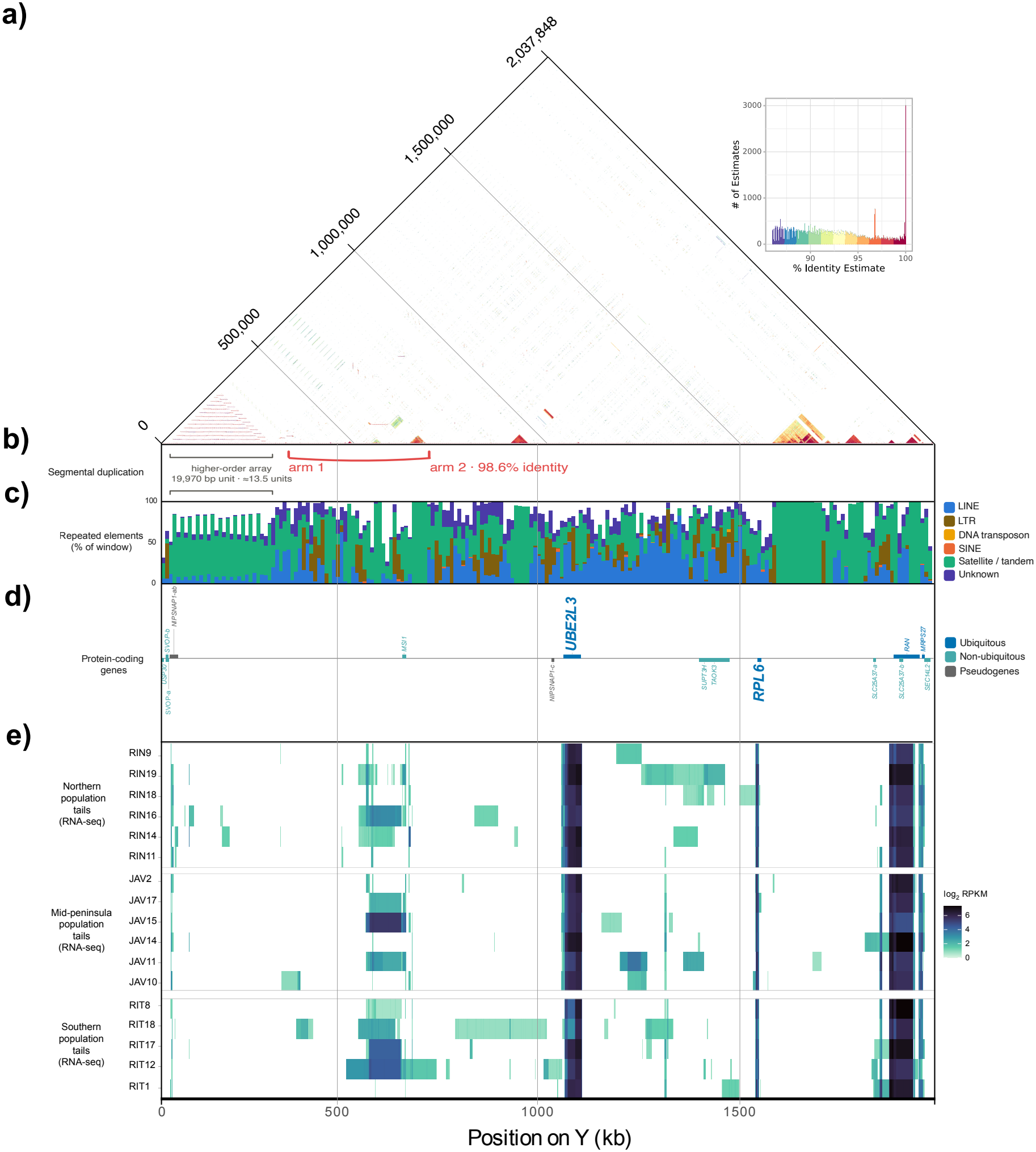
The Y chromosome of *Urosaurus nigricauda*. **a)** Conservation of repetitive regions based on ModDotPlot analysis. Red and orange dots indicate higher identity, whereas yellow, green, and blue indicate lower conservation; see the histogram at the top of the figure for further details on conservation versus frequency. **b)** Position and percent identity of the segmental duplication. **c)** Histogram showing the composition of repetitive elements in 10 kb windows. The color code for the different types of repetitive elements is shown to the right of the panel. **d)** Position and expression specificity of the 12 protein-coding genes. The color code for the different expression specificities is shown to the right of the panel. **e)** Expression levels in 2 kb windows for tail tissues in the three populations from the Baja California peninsula; RIN, Rancho Rinconcito (29°10’34"N 114°06’38"W); JAV, San Javier (25°42’51"N 111°32’00"W); RIT, Santa Rita (24°34’48"N 111°30’26"W).

ModDotPlot (Sweeten et al. 2024) analysis showed that both Y chromosomes contain discrete clusters of highly similar tandem repeats, but with most of each Y chromosome consisting of less conserved repeats (Figs. 1a and 2a). Overall, repeats cover 78.6% of the *Anolis* Y and 82.4% of the *Urosaurus* Y (Tables S1-S2). Total repeat content is enriched 1.52-fold on the *Anolis* Y and 1.62-fold on the *Urosaurus* Y relative to their respective autosomes (Tables S1-S2). By comparison, the human Y chromosomes is enriched in large clusters of recent repeats (Hallast et al. 2023; Rhie et al. 2023) (Fig. S1).

Satellite DNA is the most abundant type of repetitive element on the Y chromosomes, reaching 41.7% in *Anolis* and 45.9% in *Urosaurus* (Figs. 1c and 2c; Tables S1-S2). Satellite DNA has continued to expand more recently, particularly in *Urosaurus* (Kimura divergence < 5%; Fig. S2). LINE elements are the second most common type of repetitive element on the Y chromosomes, at 24.0% and 18.3% in *Anolis* and *Urosaurus*, respectively (Figs. 1c and 2c; Tables S1-S2). These elements show an old peak of expansion in *Urosaurus* (Kimura divergence > 15%; Fig. S2) and a more recent expansion in *Anolis* (Kimura divergence < 10%; Fig. S2). LTR retrotransposons are depleted on both the *Anolis* X and Y chromosomes (0.04-fold and 0.64-fold relative to autosomes), but in *Urosaurus* both are enriched (1.89-fold and 5.68-fold; Figs. 1c and 2c; Tables S1-S2) and recently expanded (Kimura divergence < 5%; Fig. S2). LTR in *Anolis* are very old with peaks at 18%, 25%, 29%, 33%, and 36% divergence (Fig. S2). SINEs are rare in both species, accounting for 1.11% of the *Anolis* Y and 0.16% of the *Urosaurus* Y (Figs. 1c and 2c; Tables S1-S2). The small amount of SINE present on the *Urosaurus* Y is very young (Kimura divergence 1.24%; Fig. S2). The unannotated fraction of repeats in the *Urosaurus* Y has an accumulation peak at 20–24% divergence, a second peak at 10% divergence and very recent peak at 0% of divergence (Fig. S2). These unknown repeats are composed almost entirely of short dispersed families Tables S1-S2). In contrast, in *Anolis*, the fraction of unannotated elements has remained constant over time (Fig. S2), although with very few recent expansions.

The *Anolis* Y carries a single inverted segmental duplication that is 8.3 kb long (Fig. 1b). The two arms of the duplication, at 628,869–637,196 and 899,526–907,849 bp, are 99.84% identical. The *Urosaurus* Y carries a higher-order repeat array spanning 22,889–292,704 bp, built from approximately 13.5 copies of a 19,970 bp unit (Fig. 2b). Each unit comprises about 10 kb of SRF-like satellite together with an 820 bp CR1 element inserted into it, and units are 94–99% identical. Three pseudogenised copies of *NIPSNAP1-Y* are found within the array, spaced 115,846 and 115,780 bp apart. In addition, the *Urosaurus* Y carries one inverted segmental duplication that is 6.8 kb long and 98.6% identical at 333,900–340,700 and 704,000–710.900 bp (Fig. 2b). Neither Y chromosome has large palindromic sequences.

### Gene Repertoires on the Y chromosomes

Although the *Urosaurus* Y chromosome is 1.8-fold the size of the *Anolis* Y, it contains almost half of the genes. We annotated 23 genes on the *Anolis* Y (Fig. 1d; Table S3; multi-copy genes are counted once) and 12 genes on the *Urosaurus* Y (Fig. 2d; Table S4). In *Anolis*, 21 genes represent ancestral Y gametologs (genes that were present in the proto-sex chromosomes). Based on the number of annotated genes on X chromosomes across pleurodonts, we can infer that the proto-sex chromosomes contained around 320 genes. Thus, the *Anolis* Y would have lost ∼93% of its original content and *Urosaurus*, with only nine Y gametologs, would have lost of ∼97% of the original content.

Contrary to the mammalian Y chromosomes, we found that very few genes have arrived on the pleurodont Y: two added genes in *Anolis* (*PRKRIR-Y* and *CCDC74B-Y*) and three added genes in *Urosaurus* (*SLC25A37-Y*, *MRPS27-Y*, and *SUPT3H-Y*; Tables S3-S4). In addition, very few genes are present in multiple copies: two copies of *GAL3ST1-Y* and *DENR-Y* in *Anolis*, and two copies of *SLC25A37-Y* and *SVOP-Y* plus three copies of *NIPSNAP1-Y* in *Urosaurus* (*NIPSNAP1-Y* copies are pseudogenised). There is, therefore, a complete absence of ampliconic genes in these species.

Comparisons of gene lists between the two Y chromosomes revealed four conserved genes: *RPL6-Y*, *UBE2L3-Y*, *SVOP-Y*, and *USP30-Y*. Pairwise *d*_S_ values for X/Y gametologs indicate that *RPL6* and *UBE2L3* (in both species), *PPP1CC* (in *Anolis*), and *RAN* (in *Urosaurus*) are the most divergent (*d*_S_ > 0.5; Fig. 3; Tables S3-S4). Other Y-linked genes have *d*_S_ values below 0.5, with most X/Y pairs showing *d*_S_ values below 0.2, including *SVOP* and *USP30*, which have *d*_S_ values close to zero (Fig. 3; Tables S3-S4), indicating recent X/Y divergence. Older genes (*RPL6-X* and *UBE2L3-X*) are located in the same region of the X chromosome, whereas younger genes cluster together in two regions of the X (at the edge and the middle of the chromosome) forming what appear to be two independent stratification events (Fig. 3).

**Figure 3.**
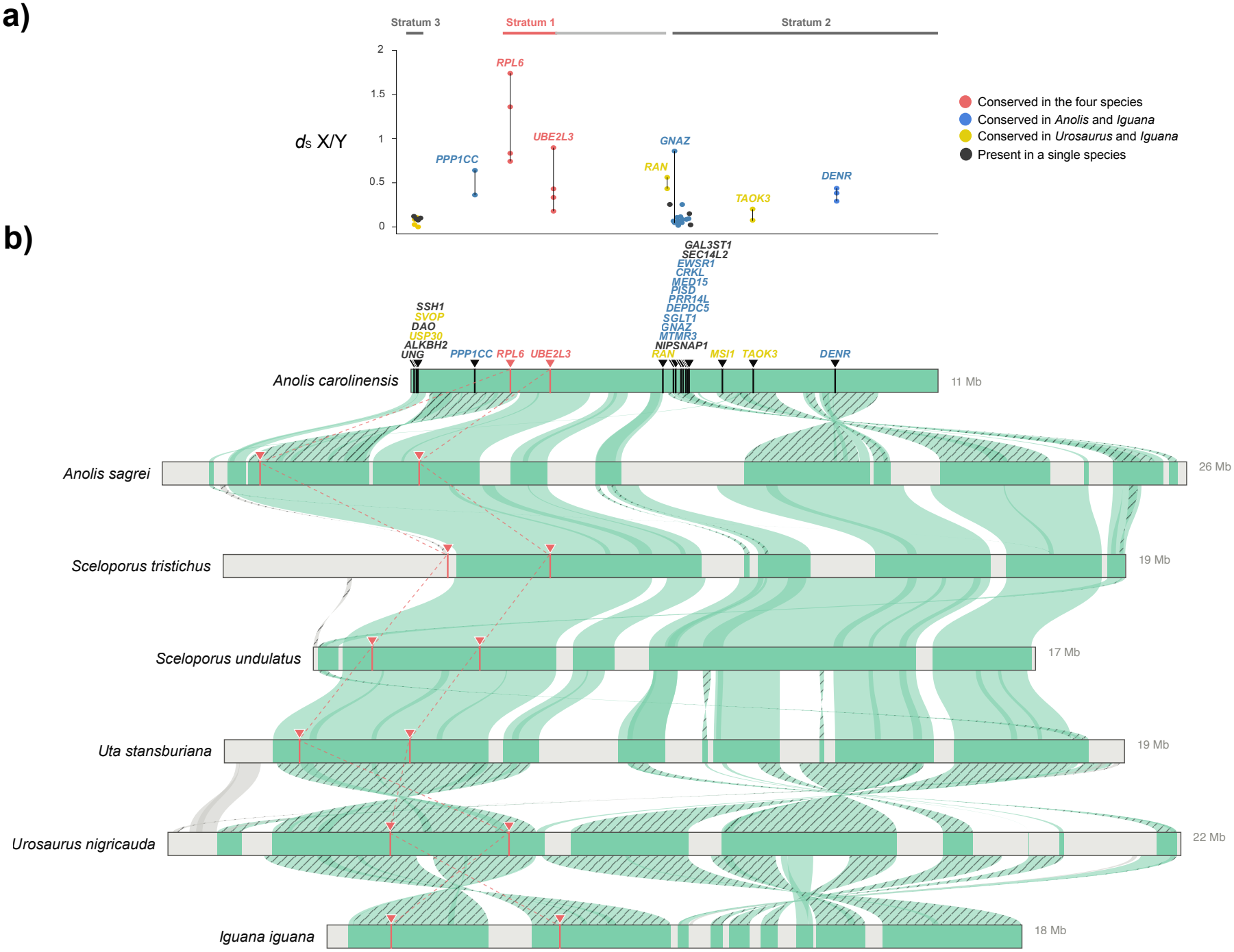
X/Y divergence and synteny of the X chromosome in pleurodonts. **a)** Synonymous substitutions per synonymous site (*d*_S_) of X/Y gametologs according to the position of the X gametologs on the *Anolis carolinensis* X chromosome. Where an X/Y gametolog pair is present in more than one species, *d*_S_, estimates for all X/Y pairs are shown and connected by a line. Color of the dots indicates how Y gametologs are shared across the four species (color key to the right of the panel). The proposed strata on the X chromosome are indicated at the top of the panel. **b)** Synteny of the X chromosome across seven pleurodont species with assembled genomes. For *A. sagrei*, only the ancestral X region is plotted. The positions of X gametologs are shown for *A. carolinensis*, and the specific positions of *RPL6-X* and *UBE2L3-X* are shown for all species.

In a previous study using RNA-seq data (Marin et al. 2017), four Y-linked genes were identified as shared between *A. carolinensis* and the banded Fiji iguana (*Brachylophus fasciatus*; divergence time of 109 Ma; age estimate from TimeTree; Kumar et al. 2022). These four genes were *PPP1CC-Y*, *RSPH14-Y* (*RTDR1*), *RPL6-Y*, and *UBE2L3-Y*. In that study, the authors proposed that *RPL6-Y* and *PPP1CC-Y* belonged to the first stratum on the Y, but the results were inconclusive for *RSPH14-Y* (*RTDR1*) and *UBE2L3-Y*. Given that the NCBI database contains two pleurodont assemblies (*Anolis sagrei* -GCA_037176765.1- and *Iguana iguana* -GCA_051529865.1-) that include unpublished Y chromosome sequences, we used the reported gene contents to compare the gene repertoires present in these genomes against the Y-linked genes on *A. carolinensis* and *U. nigricauda* Y chromosomes. We found that only *RPL6-Y* and *UBE2L3-Y* are conserved across all four species. In agreement with this, *RPL6* has the largest *d*_S_ values between X/Y gametologs in all four species (Fig. 3). Moreover, phylogenetic analyses indicated that *RPL6* X/Y, *UBE2L3* X/Y, and *RAN* X/Y sequences ceased recombining before the split of pleurodonts and acrodonts (i.e., agamids and chameleons; Fig. 4a–b). Topologically constrained trees for *RPL6*, *UBE2L3*, and *RAN*, forcing pleurodont monophyly, were 4.4, 18 and 0.6 log-likelihood units worse than the unconstrained trees, respectively. The statistical comparisons between tree topologies for *RPL6* and *UBE2L3* were close to significance, whereas that of *RAN* was not (AU test; *RPL6*, *P* = 0.09; *UBE2L3*, *P* = 0.054; *RAN*, *P* = 0.28; Fig. S3). We repeated the analysis concatenating the sequences of *RPL6* and *UBE2L3* to gain further statistical power. In this case, the constrained tree was statistically rejected (AU test, *P* = 0.026; Fig. S3). These results suggest that the first Y-linked genes to stop recombining with the X were *RPL6-Y* and *UBE2L3-Y* and that this process most likely preceded the divergence of acrodonts.

**Figure 4.**
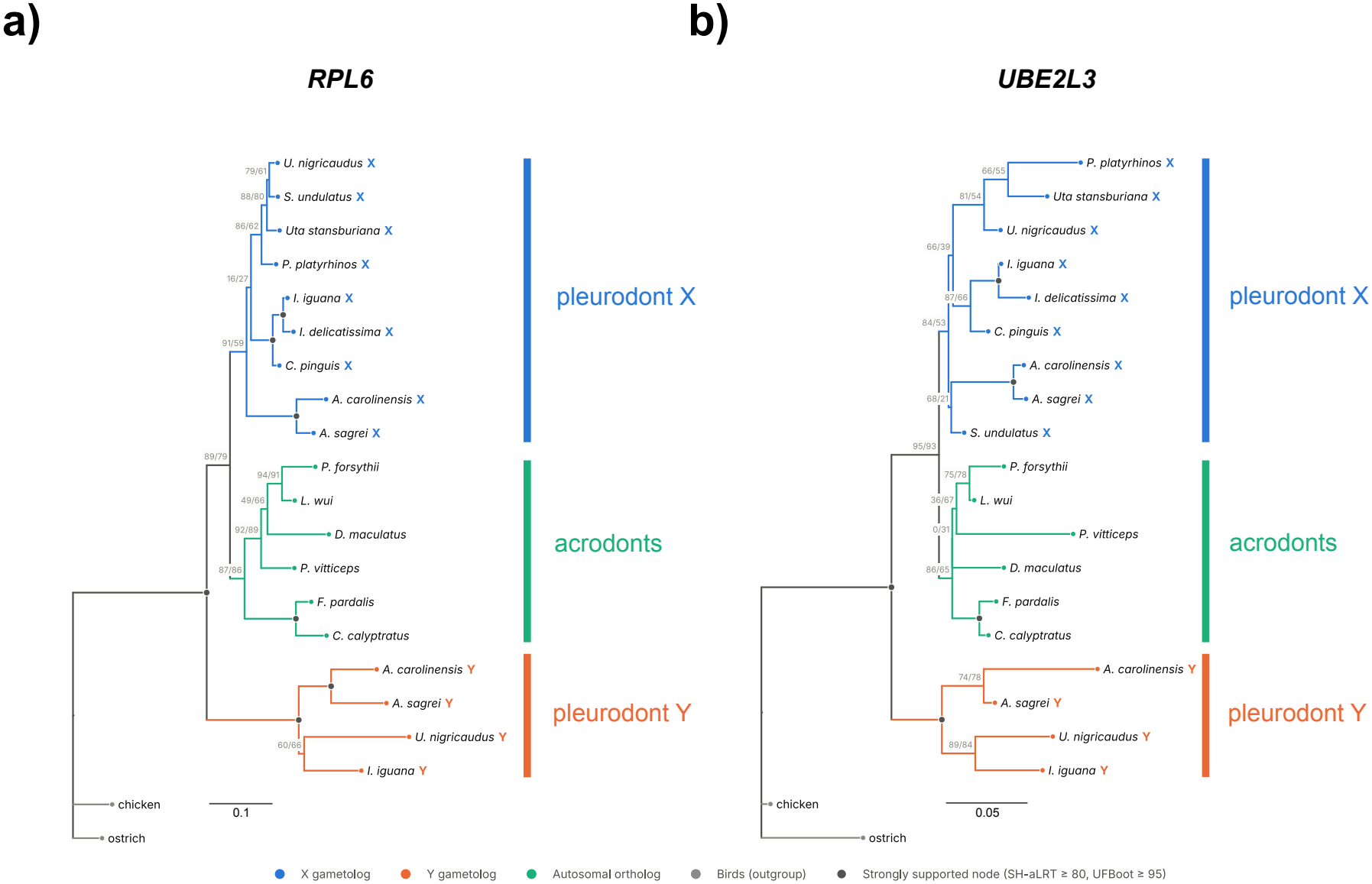
Maximum likelihood phylogenetic tree reconstructions for *RPL6* and *UBE2L3*. **a)** Maximum likelihood phylogenetic tree for *RPL6*, with Y gametologs in orange, X gametologs in blue, ortholog sequences in acrodonts in green, and orthologs in birds in grey (outgroup). Grey dots at specific nodes indicate strong statistical support (SH-aLRT ≥ 80 and UFBoot ≥ 95). 286 codons used, partitioned by codon position (positions 1+2 vs. position 3), each with its own substitution model and rate multiplier selected by BIC (Bayesian information criterion). **b)** Similar to a) but for *UBE2L3* X/Y gametologs and ortholog sequences in acrodonts and birds; 182 codons used.

Phylogenetic analyses of the other Y-linked genes indicate that their X/Y divergence occurred within the pleurodont clade (Figs. S4–S8). These Y genes show scattered conservation across the four species, with 17 genes shared between *A. carolinensis* and *I. iguana* and three genes shared between *A. carolinensis* and *A. sagrei* (Fig. 3; Fig. S9). In addition, *U. nigricauda* and *I. iguana* share eight genes, and two are shared between *U. nigricauda* and *A. sagrei* (Fig. 3; Fig. S9). Only *DENR* and *PPP1CC* appear to have diverged at the base of Pleurodonta (Fig. S4). Other genes, although shared between distant species, were independently recruited to the Y (Figs. S4–S8).

Similar to many genes on the mammalian Y, surviving genes on the pleurodont Y have functions related to male-specific processes, with cases such as *PISD* (regulation of epididymal development, sperm maturation, and storage), *SGLT1* (sperm energetics, motility and fertility), *RSPH14* (part of the flagellar axoneme of mammalian spermatozoa), *PPP1CC* (male infertility due to impaired spermatogenesis), and *CRKL* (development of both the upper and lower male genitourinary tract). Additional examples include *CCDC74B* (microtubule-associated protein highly expressed in human testis), *EWSR1* (male mouse fertility), *GAL3ST1* (production of seminolipid, a primary glycolipid in the testis), *MSI1* (critical regulator of testis germ cell development and meiosis in *Drosophila*), and *SUPT3H* (development of the reproductive system). See Tables S3-S4 for more details and references.

### Expression Patterns on the Y chromosomes

The extensive RNA-seq data available for *A. carolinensis* allowed us to explore expression patterns in somatic and gonadal tissues of adults and embryos. We found that 46.4% of the Y chromosome is transcribed in at least one tissue (Fig. 1e). Dividing the *Anolis* Y into 573 bins of 2 kb, we observed that 307 bins (53.6%) were silent, 155 bins (27%) constitutive, 71 bins (12.4%) embryonic, 27 bins (4.7%) adult-somatic, and 13 bins (2.3%) germline-restricted (Fig. 1e). Notably, stratum 1 genes *RPL6-Y* and *UBE2L3-*Y have higher expression levels in embryonic tissues (Fig. 1d–e; Fig. 5a), together with *EWSR1-Y* and SSH1*-Y*. As observed on the mammalian Y, a substantial number of genes on the *Anolis* Y show testis-biased expression, including the Y gametologs *PPP1CC-Y*, *SGLT1-Y*, *UNG-Y, ALKBH2-Y*, and *DENR-ab-Y*, as well as the two added genes *PRKRIR-Y* and *CCDC74B-Y* (Fig. 1d and Fig. 5a). The most transcribed genes on the Y are *RPL6-Y*, *UBE2L3-Y*, *PPP1CC-Y*, *PRKRIR-Y*, and *EWSR1-Y* (Fig. 1d; Fig. 5a). Other Y-linked genes show low-to-medium expression levels (log_10_ RPKM < 3; Fig. 1e; Fig. 5; Tables S3-S4). Isoforms of Y-linked genes show conserved tissue specificity (Fig. S10). With the exceptions of *MED15-Y* and *MTMR3-Y*, all other Y-linked genes show reduced expression relative to their X counterparts (Fig. 5a). In cases such as *RPL6-Y*, *PPP1CC-Y*, and *EWSR1-Y*, the expression levels are 10.6-fold, 6.5-fold, and 5.3-fold lower, respectively, than those of the X gametologs (Wilcoxon signed-rank test, *P* < 0.05; Fig. 5a).

**Figure 5.**
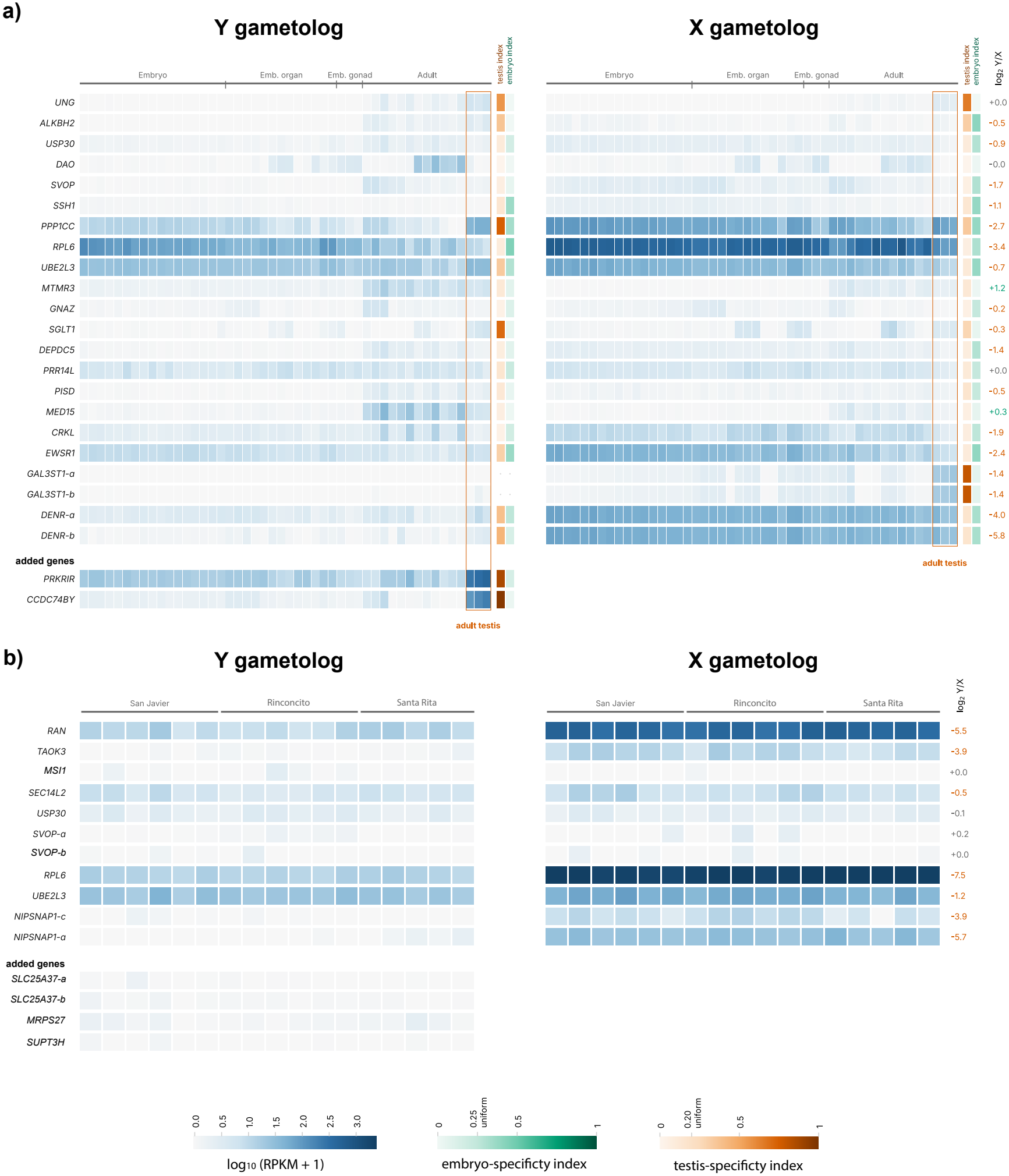
Expression patterns of Y and X gametologs in *Anolis carolinensis* and *Urosaurus nigricauda*. **a)** Expression levels (log10 [RPKM + 1]) for the 21 X/Y gametologs and two added genes in *A. carolinensis* (duplicated genes are counted as one). Each square represents a different sample and the intensity of the blue fill indicates the expression level, with more intense blue representing higher expression. Expression patterns are organized from left to right as follows: whole embryo, embryonic somatic tissue, embryonic gonads, adult somatic tissue, and adult testis. The testis-specificity index (median expression in testis divided by the sum of expression across adult tissues) is shown in an additional column in shades of orange, with darker orange representing greater specificity. Similarly, the embryonic-specificity index (median expression in embryonic tissues divided by the sum of expression across tissues) is shown in an additional column in shades of green, with darker green representing greater specificity. Expression ratios (log2) of Y to X gametologs are shown to the right of the panel: negative values in orange indicate lower expression of the Y gametolog relative to its X counterpart, positive values in green indicate higher expression of the Y gametolog, and values in grey indicate similar expression between gametologs. **b)** Expression levels (log10 [RPKM + 1]) for the nine X/Y gametologs and three added genes in *U. nigricauda* (duplicated genes are counted as one). Each square represents a different sample of tails from a different individual from the three populations of the Baja California peninsula. Expression ratios (log2) of Y to X gametologs are shown to the right of the panel: negative values in orange indicate lower expression of the Y gametolog relative to its X counterpart, positive values in green indicate higher expression of the Y gametolog, and values in grey indicate similar expression between gametologs.

For *U. nigricauda*, RNA-seq data were limited to tails from male individuals from three populations from the Baja California peninsula. We found that most of the Y chromosome is not expressed in this tissue. In fact, transcription of the *U. nigricauda* Y is concentrated almost entirely at three loci, which correspond to the locations of *UBE2L3-Y*, *RPL6-Y*, and *RAN-Y* (Fig. 2e; Fig. 5b). The embryonic-biased genes *UBE2L3-Y* and *RPL6-Y* in *Anolis* are among the most expressed in the tail of *Urosaurus*. However, Y-linked genes show a large reduction in expression relative to their X gametologs, with *RAN-Y*, *TAOK3-Y*, *RPL6-Y, UBE2L3-Y*, and *NIPSNAP1-Y* being 45-fold, 15-fold, 181-fold, 2.3-fold, and 52-fold lower, respectively, than the X gametolog expression (Wilcoxon signed-rank test, *P* < 0.05; Fig. 5b).

## Discussion

### A PAR-less Y in two distantly related pleurodonts

In this work, we assembled the Y chromosomes of *A. carolinensis* and *U. nigricauda* using PacBio HiFi reads scaffolded with Hi-C and Omni-C data, respectively. Both derive from proto-sex chromosomes that were micro-chromosomes (Alföldi et al. 2011; Marin et al. 2017), and both have been reduced by extensive decay (over 90% of the ancestral gene content has been lost) to extremely small elements: 1.1 Mb in *Anolis* and 2.0 Mb in *Urosaurus*. To our knowledge, these are the smallest sex chromosomes assembled in amniotes. Neither Y retains a PAR. Independent support of this result comes from *A. sagrei*, in which the ancestral X has been extended by autosomal fusions at both ends, and only parts of the newly added material show equal male and female coverage (Geneva et al. 2022), indicating that the PAR of that species is entirely new and that the ancestral pleurodont sex chromosome pair did not present a PAR. Absence of the PAR is not unusual among amniotes. The African pygmy mouse *Mus mattheyi* and the Mongolian gerbil *Meriones unguiculatus* have fully differentiated sex chromosomes that segregate without recombining, held together instead by a SYCP3-rich structure that persists to metaphase I and is sufficient to direct the two homologues to opposite poles (de la Fuente et al. 2007; Gil-Fernández et al. 2021). Marsupial Y likewise neither synapse, form a synaptonemal complex, nor recombine with the X (Marín-Gual et al. 2022). Our data cannot resolve how the pleurodont X and Y segregate and future work would be required to determine what kind of mechanism operates.

### Convergent trajectories with the mammalian Y

The pleurodont and therian XX/XY systems originated at a comparable age (∼160 and ∼180 My, respectively; Marin et al. 2017; Cortez et al. 2014), and they have followed convergent evolutionary trajectories: retention of a small, non-random subset of ancestral genes, massive accumulation of repetitive sequences, reduced expression of the Y gametologs, and acquisition of testis-biased genes from autosomes. That two systems that originated from different ancestral proto-sex chromosomes show the same patterns supports the hypothesis that these outcomes are associated with the decay process and natural selection rather than with any specific property of the proto-sex chromosomes.

The landscape of repetitive elements indicated that ∼78% of the pleurodont Y consists of repetitive elements, with satellite DNA being the most abundant class, followed by LINEs. These are the same two most abundant classes in the human Y chromosome. In humans, satellite and simple repeats account for 57.8% of the chromosome with notable ∼30 Mb heterochromatic Yq12 block that is composed of complex arrays of the DYZ1 and DYZ2 satellites (Hallast et al. 2023; Rhie et al. 2023). Other common repetitive elements on the human Y are LINE (10.3%), LTR (7.3%), and SINE (7%) (Rhie et al. 2023). *Anolis* Y shows recent amplifications of satellite and LINE repeats, whereas *Urosaurus* has had more recent expansions of LTR, SINE and unclassified repeats. The repeat content of the Y has therefore change independently in each lineage after the species diverged.

### Differences with the mammalian Y

The architecture of the Y pleurodont is different from that of the mammalian Y. We detected a single segmental duplication on each Y, orders of magnitude smaller than the palindromes of the human Y, which reach several megabases with identities above 99.9% that are maintained by intrachromosomal gene conversion (Rozen et al. 2003; Skaletsky et al. 2003). Consistent with this, almost all pleurodont Y genes are single-copy, with a small number present in two or three copies, and there are no ampliconic gene families comparable to *DAZ*, *CDY*, *HSFY*, *VCY*, *RBMY* or *TSPY* (Skaletsky et al. 2003). We propose that the lack of ampliconic families may be associated with the small size of the pleurodont Y, which cannot accommodate large ampliconic structures. Although, it is worth noticing that the *Urosaurus* Y carries a ∼270 kb higher-order repeat array (13.5 x 19,970 bp) that contains three pseudogenised copies of the *NIPSNAP1*-Y gene, which could be interpreted as close equivalent of an ampliconic structure.

### Parallel retention of a small gene set

The Y chromosomes are very small, so it is not surprising that the Y gene repertoires are also very small. Interestingly, the *Anolis* Y chromosome is about half the size but has retained about twice the number of Y genes compared to the *Urosaurus* Y. This is probably related to the differential accumulation of repetitive elements that may have increased the size of the Y chromosomes while facilitating gene loss through non-homologous recombination.

*RPL6*, *DENR* and *UBE2L3* are broadly expressed genes involved in translation and protein turnover. In contrast, *PPP1CC*, and other Y-linked genes, as well as the genes acquired by the pleurodont Y from autosomes, show the testis-biased expression expected from genes with male-beneficial functions. The pleurodont Y, therefore, appears to carry both of the gene classes recognized on the mammalian Y: broadly-expressed and testis-specialized genes (Bellott et al. 2014).

Based on the phylogenetic analyses, only *RPL6-Y*, *UBE2L3-Y*, *RAN-Y*, *PPP1CC-Y* and *DENR-Y* appeared to have diverged from their X gametologs in the ancestor of modern pleurodonts, whereas the remaining Y genes, although shared between distant species, seem to have arisen independently in the lineages. This pattern of parallel retention is expected when Y-linked genes are selected for their functions, and mirrors the convergent survival of a common gene set across therian Y chromosomes (Bellott et al. 2014).

### Genes from Stratum 1

In placental mammals, only seven ancestral Y gametologs are conserved across all major clades (divergence ∼90 Ma), with an additional five Y gametologs having been lost once or twice across lineages (Martínez-Pacheco et al. 2020). However, only *SRY* and *RBMY* are among the universally conserved Y gametologs from stratum 1 (Martínez-Pacheco et al. 2020). *SRY* is the sex-determining gene in therian mammals (Berta et al. 1990) and *RBMY* is a multi-copy gene with a key role in regulating pre-mRNA splicing during spermatogenesis (Venables et al. 2000; Abid et al. 2013). So, as Y decay progresses over more than 100 million years, it would seem that very few crucial Y-linked genes can remain conserved across species.

Very few candidates have been proposed as sex-determining genes in reptile (Zhu et al. 2022; Guo et al. 2025). *Anolis* sp., *Urosaurus*, and *Iguana* diverged ∼109 Ma (age estimate from TimeTree; Kumar et al. 2022) and share only two Y-linked genes, *RPL6-Y* and *UBE2L3-Y*. *A. carolinensis*, *RPL6-Y* has the largest *d*_S_ values, making it the oldest Y gene on these chromosomes and, therefore, the strongest candidate for the pleurodont sex-determining locus. Both genes have documented roles in male reproduction in other systems: the RpL6 protein is required for self-renewal and differentiation in the *Drosophila* testis and for male fertility through its interaction with the Srlp protein, indicating regulatory activity beyond its structural role in the ribosome (Yu et al. 2019), while the UBE2L3 protein is required for spermatocyte meiosis and the formation of mature haploid spermatids (Lv et al. 2024).

The role of *RPL6-Y* in sex determination remains a hypothesis based on its remarkable conservation across species and its early differentiation on the Y chromosome. Establishing the mechanism by which *RPL6-Y* may trigger testis development would require further analyses during gonadal development. The embryonic-preferred expression of *RPL6-Y* is consistent with the hypothesis, although the Y gene is expressed at a lower level than its X counterpart. We cannot rule out, therefore, retention of *RPL6-Y* for dosage reasons or male-beneficial functions, which may be a simpler explanation for a ribosomal protein gene. In fact, other ribosomal proteins have been retained on Y chromosomes in other amniote species. For example, *RPS4Y1* and *RPS4Y2* are present on some placental Y chromosomes (Andrés et al 2008) and *RPL10Y* is on the marsupial Y (Cortez et al. 2014). Of these three genes, *RPS4Y2* has been associated with spermatogenesis in primates (Lopes et al. 2010).

### Dosage compensation and the stability of the pleurodont XY

*RPL6-Y* and *UBE2L3-Y* diverged from their X counterparts before the split between the two major iguanian clades, pleurodonts and acrodonts. This is notable because acrodonts (agamids and chameleons) did not retain the XY system, and instead possess temperature-dependent sex determination or recently evolved ZZ/ZW systems (Ezaz et al. 2005, 2009; Rovatsos et al. 2015).

Evolution of sex chromosomes is probably a complex, non-linear process (Kratochvíl et al. 2021). The pattern we observe in pleurodonts, however, is consistent with the “evolutionary trap” hypothesis that proposes that differentiated sex chromosomes become progressively harder to replace as degeneration proceeds (Pokorná and Kratochvíl 2009). In pleurodonts, complete male-specific X up-regulation mediated by the lncRNA *MAYEX* (Marin et al. 2017; Tenorio et al. 2024) means that a transition to a new system would require three changes at once: loss of the Y, establishment of a new sex-determining trigger, and dismantling or re-targeting of a chromosome-wide dosage compensation machinery whose disruption would be deleterious in both sexes. The resulting stability is remarkable since the same XX/XY system has been retained across eleven families and more than a thousand species for over 100 million years (Gamble et al. 2014; Altmanová et al. 2026). This hypothesis could also fit the stability of the XX/XY system in therian mammals and their X-specific complex dosage compensation mechanisms (Alfeghaly and Rougeulle 2025).

Under this scenario, the lineages that changed sex determination system did so before the sex chromosomes were too differentiated. Acrodonts diverged from pleurodonts while the Y was presumably still gene-rich and before full dosage compensation was established. The single pleurodont family to have replaced its sex chromosomes, Corytophanidae (Acosta et al. 2019; Nielsen et al. 2019), would fit the same logic if corytophanids branched early within Pleurodonta. Relationships among pleurodont families are poorly resolved owing to their rapid radiation around 100 Ma (Townsend et al. 2011; Streicher et al. 2016; Burbrink et al. 2020), but our *RPL6* tree places *Basiliscus vittatus* (family Corytophanidae, order Squamata) at the base of Pleurodonta with significant support (Fig. S11), consistent with this scenario. This is not the case for *UBE2L3*, where the *B. vittatus* branch lacks any statistical support (Fig. S11).

We note a caveat in this hypothesis since a single-gene tree built partly from rapidly evolving Y sequences (longer branches) is vulnerable to rate artefacts, and the corytophanid specific XX/XY system are based on the unresolved phylogenies of Squamata (Acosta et al. 2019). Establishing the origin of the *MAYEX*-mediated compensation system relative to the divergence of acrodonts and corytophanids could help validate our hypothesis.

## Materials and Methods

### Y chromosome assembly

For *A. carolinensis* high-molecular-weight DNA was isolated from flash-frozen brains using the Monarch HMW DNA Extraction Kit for Cells & Blood (New England Biolabs). DNA quality, quantity, and fragment size were assessed using a Qubit 4 fluorometer (Thermo Fisher Scientific) and a TapeStation 4200 (Agilent Technologies). The library was sequenced on a PacBio Sequel Revio in HiFi mode at the Laboratorio de Servicios Genómicos in the LANGEBIO, Irapuato, Mexico. We obtained 100.9 Gb of reads (∼53× coverage). A draft genome was assembled using hifiasm (v0.19.7-r598) (Cheng et al. 2021) with Hi-C settings. To improve and correct the scaffolding, we used male Hi-C libraries from a previous study (Tenorio et al. 2024). Raw Hi-C reads were adapter trimmed and quality filtered using fastp v.0.22 (Chen et al. 2018). Hi-C data were mapped to the draft assembly using BWA-MEM v0.7.17 (Li and Durbin 2009) and allele-aware scaffolding was performed using YaHS v.1.2.2 (Zhou et al. 2023a) and HapHiC (v.1.0.7; Zeng et al. 2024). We mapped onto the assembled genome male and female Illumina DNA-seq data, male and female Hi-C data, and male and female RNA-seq data generated in previous studies (Marin et al. 2017; Tenorio et al. 2024). Secondary and supplementary alignments were discarded, and only uniquely placed alignments were conserved. We found four scaffold showing coverage in males but no coverage in females based on the Illumina read mapping. We confirmed that these scaffolds belonged the Y chromosome of *A. carolinensis* by mapping with BLASTN the previously identified Y-linked transcripts (Marin et al. 2017) and by locating homologs of X-linked genes using BLASTN searches. The final assembly (Fig. S12) was done by remapping the Hi-C data and manually correcting the scaffold’s orientation.

For *U. nigricauda*, we mapped Illumina reads from 44 males and 41 females from a previous study (Davalos-Dehullu et al. 2026) onto the 327 scaffolds of the reference genome (Davalos-Dehullu et al. 2023) with Bowtie2 v2.3.4.1 (Langmead and Salzberg 2012); the reference genome was assembled at a chromosome-scale level using a combination of PacBio HiFi reads and Omni-C libraries for final scaffolding. Only uniquely mapped reads were retained. We found scaffolds 15 and 30 to be male-specific, which we assembled together by remapping the Omni-C reads (Davalos-Dehullu et al. 2023) with BWA-MEM v0.7.17 (Li and Durbin 2009) and manually orienting the two scaffolds in R (R Core Team 2026) following the contact matrix, with scaffold 30 followed by scaffold 15 (Fig. S12). We confirmed that this scaffold was the Y chromosome of *U. nigricauda* by mapping with BLASTN the previously identified Y-linked transcripts from *Anolis* (Marin et al. 2017) and by detecting homologs of X-linked genes using BLASTN searches.

### Gene annotation

For *A. carolinensis* we downloaded 48 RNA-seq libraries from a previous study (Marin et al. 2017), which include data from whole embryos, embryonic somatic tissues and gonads, and adult somatic tissues and testis. For *U. nigricauda* we downloaded 17 RNA-seq libraries for tail from a previous study (Davalos-Dehullu et al. 2026). For *Anolis* and *Urosaurus*, RNA-seq reads were trimmed with fastp v.0.22 (Chen et al. 2018) and mapped onto their respective reference genomes (ENSEMBL AnoCar2.0v2 and NCBI GCA_034509955.1, respectively), with the Y chromosomes added, using HISAT2 (Kim et al. 2019). Y-specific alignments from all libraries were pooled and assembled with StringTie v2.2.1 (Pertea et al. 2015; Kovaka et al. 2019) in sensitive mode. Assembled transcripts were grouped into loci, open reading frames were predicted, and identity was assigned by BLASTX and BLASTP (Camacho et al. 2009) against the *A. carolinensis* and *U. nigricauda* proteomes. Splice junctions were checked against the GT–AG canonical motif. Loci identified as transposable-element derived (TE-a to TE-h) were not used.

We re-annotated gene by gene based on homology searches using the proteomes of both species and TBLASTN (Camacho et al. 2009) analyses on the Y. Best hits were used to build an exon model with exonerate protein2genome (Slater and Birney 2005) within a 30 kb window around the hit. The re-annotation corrected some errors in the transcript-based versions: *DENR* and *UBE2L3* had been fused into one locus; *EWSR1* was missing because it lay inside the *RPL6* locus on the opposite strand; *DEPDC5* was fragmented across five loci; *GNAZ* was missing because it is nested within the span of *RSPH14* on the opposite strand.

For both species we identified homologs of X-linked genes and homologs on autosomes using BLASTN searches. Also, we checked that the location of orthologs genes were on the chicken chromosome 15 and the human chromosomes 12 or 22, which correspond to the X chromosome in pleurodonts. Y-linked genes without homologs on the X chromosome and with orthologs on different chicken and human chromosomes were labelled as added genes.

Gene functions of Y genes were obtained from Genecards (https://www.genecards.org/) and also from PubMed searches of papers that would link the Y genes with male-specific functions.

### Repeat identification and annotation

ModDotPlot v0.9.9 (Sweeten et al. 2024) was run in static mode with --resolution 2000 --identity 86 to visualize tandem repeats on the X chromosomes. De novo libraries were built for each genome with RepeatModeler 2.0.1 using structural LTR identification (-LTRStruct; Flynn et al. 2020) and merged into a single set of 2,957 consensus sequences, so that families shared between species are counted once. Both assemblies were annotated with this library using RepeatMasker 4.1.5 (Smit et al. 2015), retaining alignments. CpG-corrected Kimura two-parameter distances (Kimura 1980) between each copy and its consensus were computed with calcDivergenceFromAlign.pl. Fragments of the same family separated by no more than 1 kb were merged for element counts; base-pair coverage was computed from unmerged fragments.

Tandem repeats were detected independently. Tandem Repeats Finder (Benson 1999) was run with parameters 2 7 7 80 10 50 2000, and repeats were classified by period as microsatellite (≤ 6 bp), minisatellite (7–100 bp) or satellite (> 100 bp). Satellite monomers were reconstructed with SRF (Zhang et al. 2023) from KMC k-mer counts (k = 151, minimum count 5; Kokot et al. 2017) and mapped back to the assembly with minimap2 (Li 2018). Higher-order structure was examined with TRASH (Wlodzimierz et al. 2023). The three tracks were consolidated with priority SRF > TRASH > TRF, intervals of lower priority being trimmed where already covered and discarded only when at least 90% covered. Each base was then assigned to a single period class with priority satellite > minisatellite > microsatellite.

Unclassified elements were compared using discontinuous megablast (Camacho et al. 2009) against classified LINE and SINE consensus sequences. A candidate was called a SINE when it covered at least 50% of the partner’s 3’ half and no more than 25% of its 5’ half, and a 3’ LINE fragment when it covered more than 35% of the 5’ half. Families with at least 20 copies on a chromosome and at least half of the gaps between consecutive copies no longer than 50 bp were called satellite.

Homology-based fragments overlapping the tandem track were removed before the two were combined, so that each base is counted once. Coverage was computed in non-overlapping 10 kb windows with BEDTools (Quinlan and Hall 2010), after merging intervals within each class, and summed over the Y, the X and the autosomal set. Sequences were extracted and indexed with SAMtools (Danecek et al. 2021).

Segmental duplications were detected by running minimap2 -DP -k19 -w19 -m200 -c (Li 2018) on the Y chromosome against itself. Blocks falling outside do the diagonal are candidate duplications. Analysis of the repetitive content within the duplications separates segmental duplication from shared tandem repeats.

### Phylogenetic reconstruction of X/Y gametologs

Nucleotide and amino acid sequences for X and Y gametologs were obtained for *A. carolinensis*, *U. nigricauda*, and *I. iguana*. Additional sequences for X gametologs were taken from annotated NCBI assemblies of *Sceloporus undulatus* (NCBI SceUnd_v1.1), *Phrynosoma platyrhinos* (NCBI MUOH_PhPlat_1.1), and *Cyclura pinguis* (NCBI rCycPin1.hap1). Sequences for autosomal orthologs for acrodont species were taken from annotated NCBI assemblies of *Pogona vitticeps* (NCBI PviZW2.1), *Phrynocephalus forsythii* (NCBI ASM2928247v1), and *Furcifer pardalis* (NCBI ASM3044067v1). *Gallus gallus* (ENSEMBL bGalGal1) and *Struthio camelus australis* (ENSEMBL ASM69896v1) served as outgroups for every gene. Gene identities were verified by best bi-directional blastp hits at an e-value < 1e-10.

Candidate sequences were aligned globally to the reference protein of their gene (BLOSUM62, gap open −11, gap extend −1, free terminal gaps). Sequences falling ≥ 20 percentage points below the squamate median identity for that gene and below 70% were removed; Y copies were exempt. Internal 15-codon windows below 25% identity to the gene reference were masked as missing data, and sequences with > 60% of their length masked were discarded.

Proteins were aligned with MAFFT v7.505 L-INS-i (--localpair --maxiterate 1000; Katoh and Standley 2013) and back-translated to codon alignments. Codon alignments were trimmed with ClipKIT v2.14.0 in codon mode (-m gappy -g 0.9 --codon; Steenwyk et al. 2020). Maximum-likelihood trees were inferred in IQ-TREE v2.3.6 (Minh et al. 2020). Codon alignments were partitioned a priori by codon position, with the partitioning scheme and substitution models selected jointly by ModelFinder under BIC (-m MFP+MERGE; Chernomor et al. 2016; Kalyaanamoorthy et al. 2017); amino-acid alignments used -m MFP. Support was assessed with 1,000 ultrafast bootstrap replicates with NNI optimisation (-B 1000 --bnni; Hoang et al. 2018) and 1,000 SH-aLRT replicates (Guindon et al. 2010). Trees were rooted on the birds, and nodes were considered strongly supported at SH-aLRT ≥ 80 and UFBoot ≥ 95.

Specifically, for *RPL6* and *UBE2L3*, we searched for additional pleurodont and acrodont sequences. We manually searched using TBLASTN (Camacho et al. 2009) the unannotated genomes of pleurodonts, *A. sagrei* (NCBI rAnoSag1.mat), *Uta stansburiana* (NCBI UCM_Usta_1) and *Iguana delicatissima* (NCBI IguDel_wgdbg2), and of acrodonts, *Laudakia wui* (NCBI ASM4028537v1), *Draco maculatus* (NCBI NNU_DrMac_1.0), and *Chamaeleo calyptratus* (NCBI ASM4364338v1). Genes were located with the NCBI web TBLASTN platform and coding sequences reconstructed by anchoring to the guide reading frame. Additional sequences for *B. vittatus* were extracted from Trinity transcripts (Grabherr et al. 2011) from a previous work (Acosta et al. 2019) using TBLASTN coordinates of the only full-length isoform.

*RPL6* and *UBE2L3* genes were analyzed with the extended dataset of sequences to confirm the support for X/Y divergence prior to the pleurodont/acrodont split. ModelFinder merged the three codon-position subsets into two in both genes. In *RPL6*, first and second positions were fitted with TPM3u+F+I+R2 (39.6% invariable sites) and third positions with K2P+G4 (ti/tv = 6.54, α = 2.18), the latter evolving 5.0× faster. In *UBE2L3*, first and second positions were best fitted by Jukes–Cantor with 80.2% invariable sites and third positions by K2P+G4 (ti/tv = 4.93, α = 1.37), 2.9× faster.

A constraint tree enforcing a single bipartition between all pleurodont sequences (X and Y copies of the four species with sex chromosomes, plus the six single-copy pleurodonts) and all remaining taxa was used for a constrained ML search (-g), under the partitioning scheme and models estimated for the unconstrained tree. The two topologies were compared by the approximately unbiased (AU) test with 10,000 RELL replicates (Kishino et al. 1990; Shimodaira 2002). Tests were run per gene and on a concatenation of *RPL6* and *UBE2L3*, partitioned by gene and codon position. *RAN* was not used in this analysis since it is not present in all four pleurodont species.

To estimate the Synonymous substitutions per synonymous site (*d*_S_) we re-used the codon-based alignments of X/Y gametologs. The *d*_S_ values were calculated using codeml (pairwise option) as implemented in the PAML package (Yang 2007).

### X chromosome synteny analysis

We compared the X chromosomes of seven pleurodont lizards spanning the families Dactyloidae, Phrynosomatidae and Iguanidae. The X-linked sequence of each assembly was extracted and renamed by species. Taxa were ordered phylogenetically, and that order defined the sequence of pairwise comparisons. The species used were *A. carolinensis*, *A. sagrei* (GCF_037176765.1; NC_090034.1 is the X chromosome), *Sceloporus tristichus* (GCA_016801065.1; CM028781.1 is the X chromosome), *Sceloporus undulatus* (GCF_019175285.1; NC_056531.1 is the X chromosome), *Uta stansburiana* (GCA_055773955.1; CM147349.1 is the X chromosome), *U. nigricauda*, *I. iguana* (GCA_051529865.1, CM121293.1 is the X chromosome). In *A. sagrei* we limited the analyses to the ancestral X (positions: 24,300,000–49,800,000) and removed the two autosomal fusions. *U. stansburiana* and *S. tristichus* lacked gene annotations, so we projected a single reference proteome onto these X chromosomes with miniprot (Li 2023). The reference was the RefSeq proteome of *A. carolinensis* using the longest-CDS isoform per gene. Projection used miniprot -t 16 --outs=0.5 -G 200k. Hits were kept at ≥ 35% amino-acid identity over ≥ 50% of the protein, retaining the best hit per protein per species but discarding proteins whose second hit reached ≥ 90% of the best score to avoid recent ambiguous paralogues. Positions of one-to-one orthologs across species were rendered as a riparian genomic plot with GENESPACE (Lovell et al. 2022) in R (R Core Team 2026). Individual X gametologs were placed on the X chromosome of *A. carolinensis* and *RPL6-X* and *UBE2L3-X* were traced across all X chromosomes.

### RNA-seq data analyses

For *A. carolinensis* we used 48 single-end libraries from males, spanning four sample classes: 17 whole embryos covering eleven developmental stages (2–3 d to 14 d), 13 embryonic organs (brain, heart, kidney, liver; 13–16 d), 3 embryonic gonads (13, 15 and 16 d) and 15 adult tissues (brain, heart, kidney, liver and testis, three biological replicates each). Libraries contained a median of 26.6 million reads (range 19.4–40.3 million). The data comes from Marin et al. 2017. For *U. nigricauda* we used 17 paired-end libraries from tails, each from a different adult male, sampled at three localities in the Baja California peninsula (San Javier, n = 6; Rancho Rinconcito, n = 6; Santa Rita, n = 5). Libraries contained a median of 32.1 million read pairs (range 22.3–74.0 million). The data comes from Davalos-Dehullu et al. 2026. San Javier corresponds to *U. nigricauda*; however, Rancho Rinconcito and Santa Rita correspond to the closely-related species *U. microscutatus*, which was synonymized with *U. nigricauda* and has only been recently proposed to be reinstated as a new species (Gottscho et al. 2025; Davalos-Dehullu et al. 2026). All libraries were trimmed with fastp v.0.22 (Chen et al. 2018) and aligned with HISAT2 v2.1.0 (Kim et al. 2019) to the reference genomes (*Anolis*, ENSEMBL AnoCar2.0v2; *Urosaurus*, NCBI GCA_034509955.1) to which we had added the Y chromosomes.

For *U. nigricauda* we also re-annotated the genes on the X chromosome, as described for the Y chromosome, using proteome searches with TBLASTN (Camacho et al. 2009) and exonerate protein2genome (Slater and Birney 2005) to produce the exon structures.

Reads were assigned to meta-genes directly from the sorted BAM files with samtools v1.19.2 (Danecek et al. 2021). Secondary and supplementary alignments were discarded, and only alignments with MAPQ 60 were retained. HISAT2 assigns MAPQ 60 only to uniquely placed alignments. Read coverage was reconstructed from the CIGAR string so that spliced alignments contribute only to the exons they cross. A read was counted once per locus. A read overlapping two different loci was discarded. Counts were expressed as RPKM: reads divided by exonic length in kilobases and by millions of input reads. Data were plotted using the ggplot2 package (Wickham 2016) in R (R Core Team 2026).

The adult-testis index was calculated as the median RPKM in adult testis divided by the sum of the five adult tissue medians (brain, heart, kidney, liver, testis). It ranges from 0 to 1, with 0.20 expected under uniform expression across tissues. The embryonic index is the median RPKM in whole embryos divided by the sum of the four sample-class medians (whole embryo, embryonic organ, embryonic gonad, adult tissue). It ranges from 0 to 1 with 0.25 expected under uniform expression.

Expression of each Y gene was compared with that of its own X gametolog as log₂((median RPKM Y + 0.5) / (median RPKM X + 0.5)). The pseudocount used was 0.5 because using 1 compresses low-expression genes toward a ratio of zero. Significance was assessed with the Wilcoxon signed-rank test in R (R Core Team 2026).

## Acknowledgments

We thank the support of the UATIs working at the Center for Genome Sciences. In particular to Alfredo Hernández, Shirley Alquicira Hernández, and Victor del Moral. We also thank Sinai López for her help.

## Data Availability

Data used in this study come from the National Center for Biotechnology Information (NCBI) Sequence Read Archive (SRA) under accession numbers PRJNA880637, PRJNA1024475, PRJNA998397, and PRJNA381064.

## Ethics Approval and Consent to Participate

All methods comply with relevant institutional, national, and international guidelines and legislation. All methods are reported in accordance with ARRIVE guidelines for the reporting of animal experiments.

