## Supplementary Figures 1-12 for "160 million years of Y chromosome evolution in lizards"

1. Department of Ecology, Faculty of Science, Charles University, Prague, Czech Republic.
2. Centro de Ciencias Genómicas, UNAM, 62210, Cuernavaca, Mexico.
3. Facultad de Ciencias Forestales, Universidad Autónoma de Nuevo León, 67700, Nuevo León, México.
4. Instituto de Biología, Departamento de Zoología, Colección Nacional de Insectos, UNAM, 04510, CDMX, Mexico.
5. Instituto de Ecología, UNAM, 04510, CDMX, Mexico.
6. LBBE - Laboratoire de Biométrie et Biologie Evolutive - UMR 5558. Villeurbanne. France.
7. Collegium de Lyon. Lyon. France.

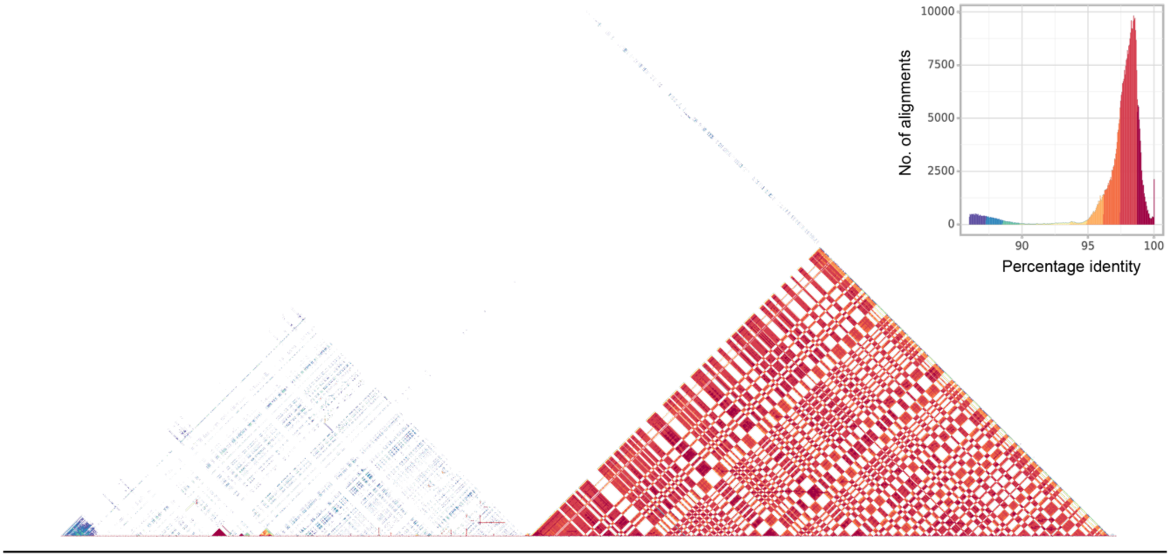


**Figure S1. The Y chromosome of human.** Conservation of repetitive regions based on ModDotPlot analysis. Red and orange dots indicate higher identity, whereas yellow, green, and blue indicate lower conservation; see the histogram at the top of the figure for further details on conservation versus frequency. More details in Hallast et al. 2023 and Rhie et al. 2023.

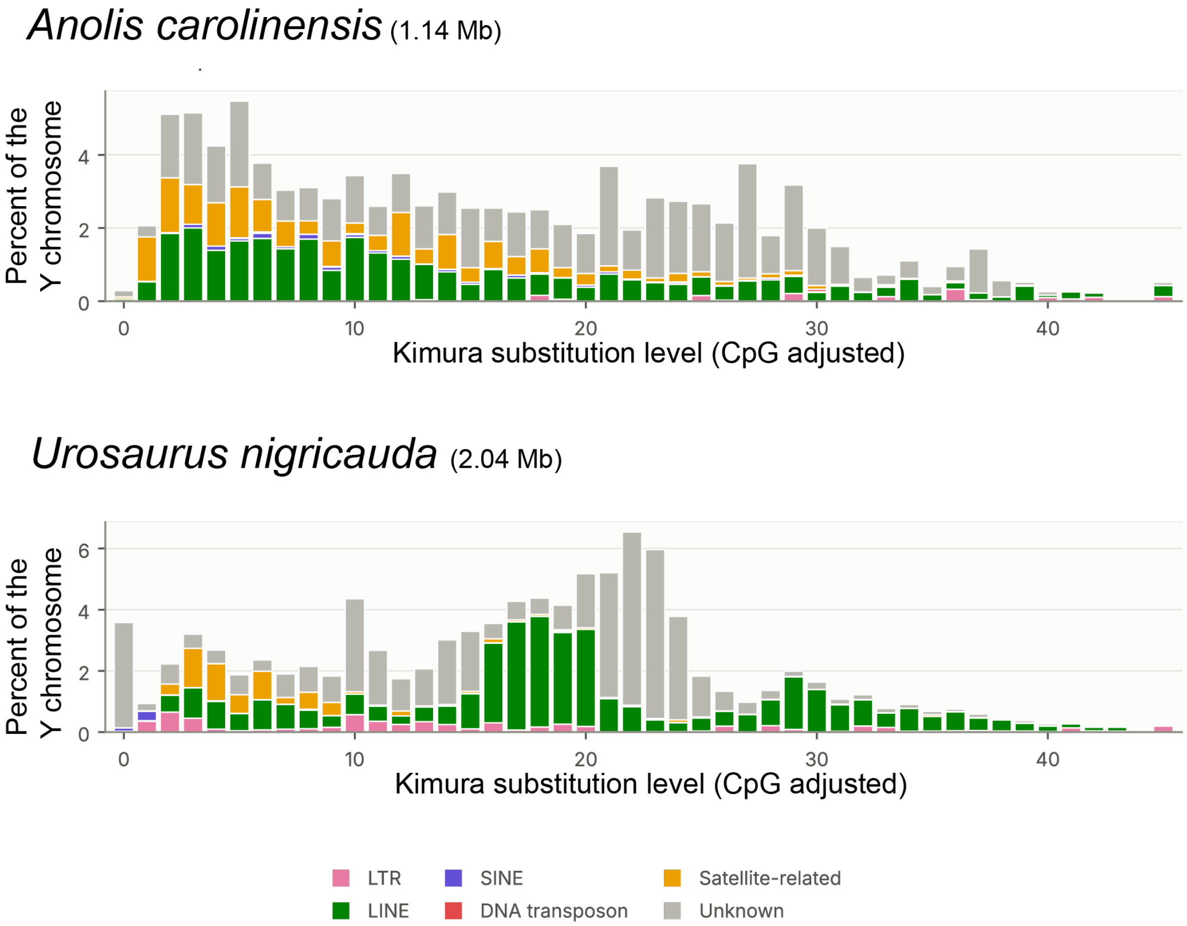


**Figure S2. Kimura substitution levels.** Histograms showing the percentage of the Y chromosome composed by different types of repeated elements and their kimura substitution level for *Anolis carolinensis* and *Urosaurus nigricauda*.

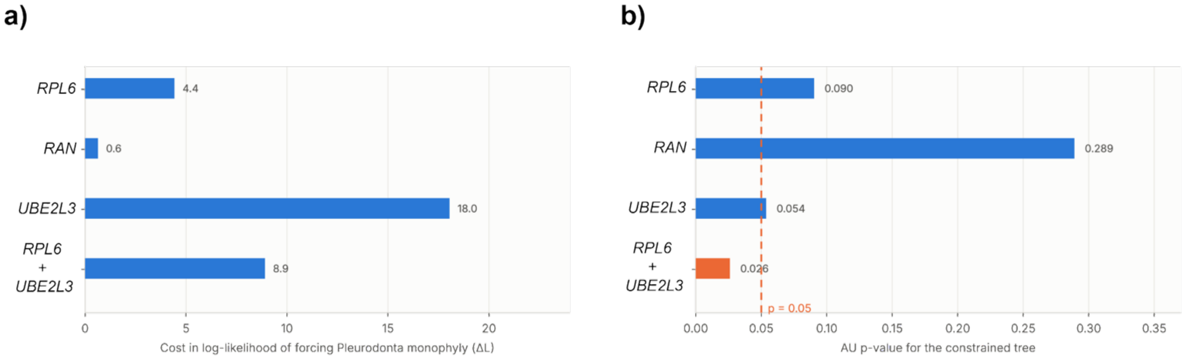


**Figure S3. Statistical comparison of a tree constraining pleurodont monophyly versus an unconstrained tree. (a)** Log-likelihood cost of forcing the monophyly of pleurodont X and Y gametologs, showing how much worse this constrained tree is compared with the unconstrained tree. **(b)** AU p-value for the constrained tree, showing whether this tree can be statistically rejected. The topology constrained to pleurodont monophyly of X and Y gametologs was rejected when the sequences of *RPL6* and *UBE2L3* were concatenated, indicating that X and Y genes likely diverged before the split of pleurodonts and acrodonts.

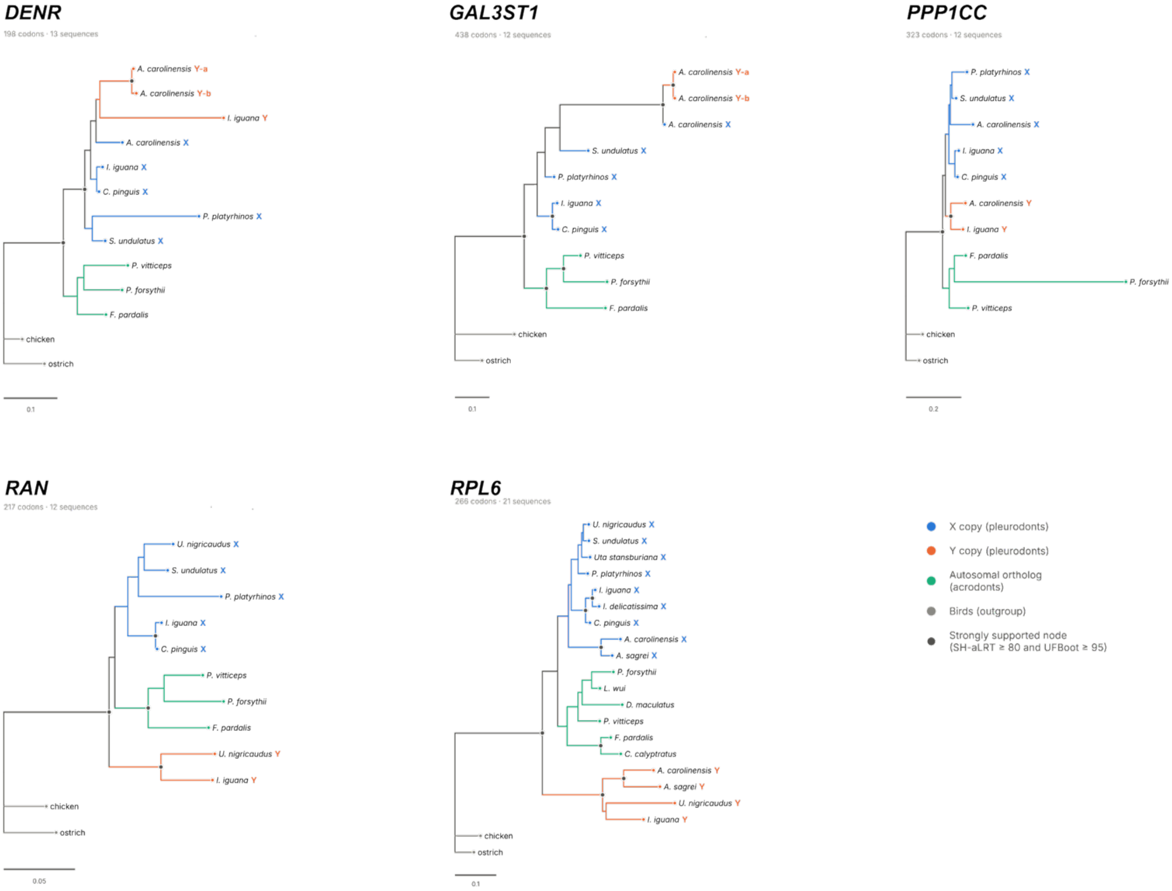


**Figure S4.** Phylogenetic trees of five Y genes.

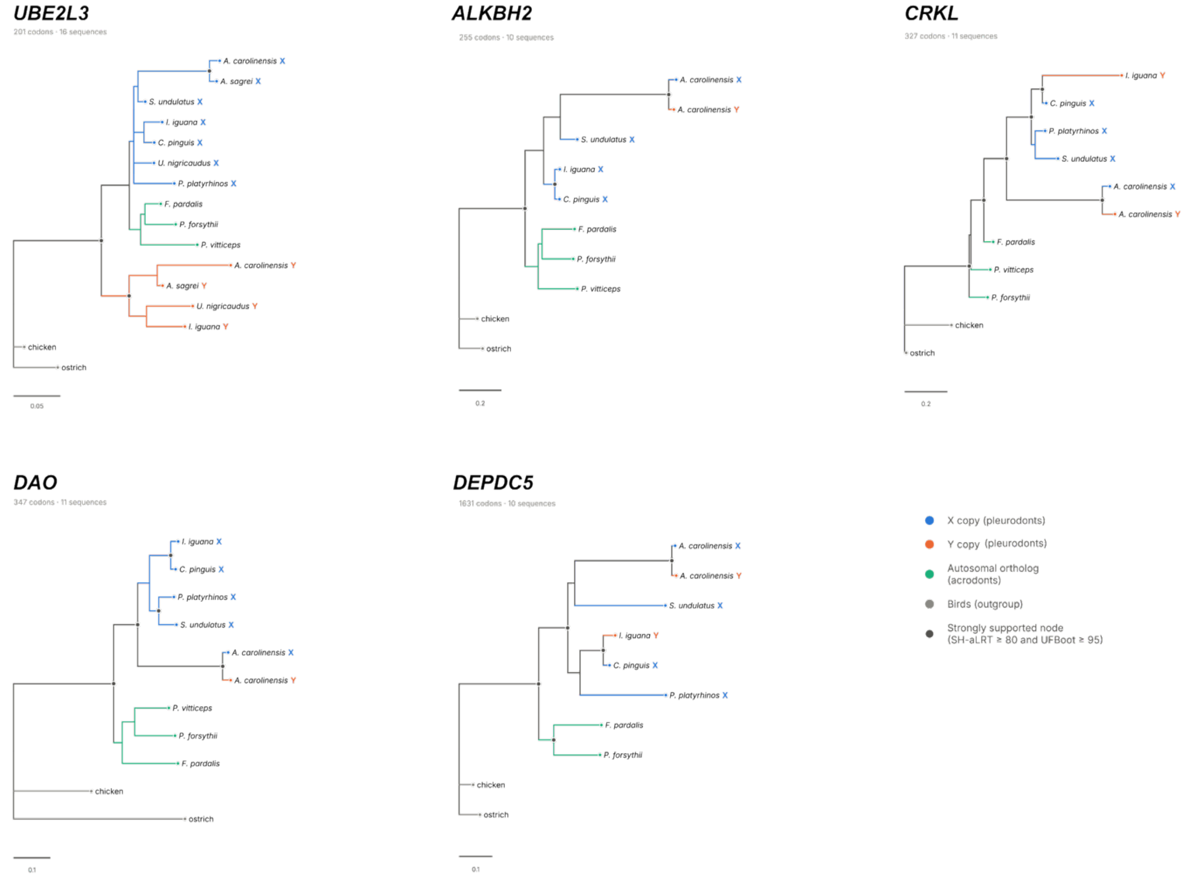


**Figure S5.** Phylogenetic trees of five Y genes.

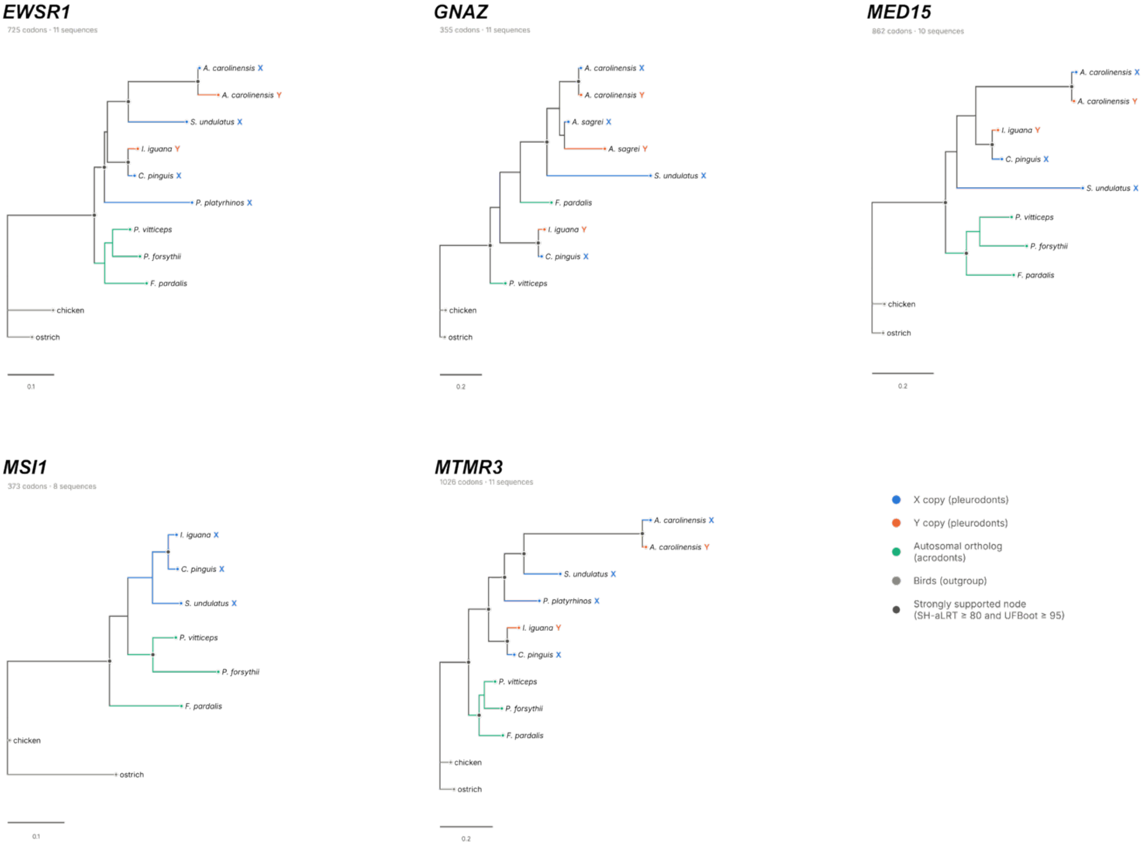


**Figure S6.** Phylogenetic trees of five Y genes.

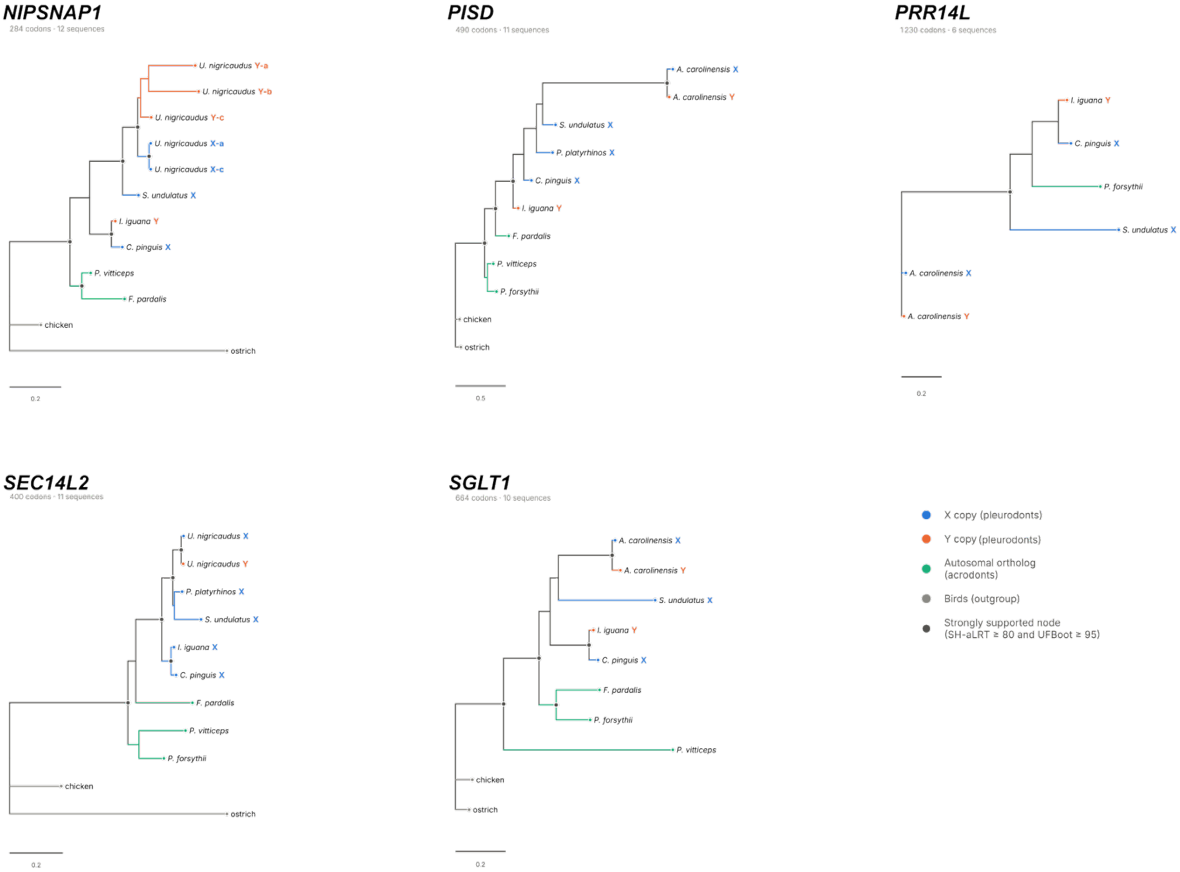


**Figure S7.** Phylogenetic trees of five Y genes.

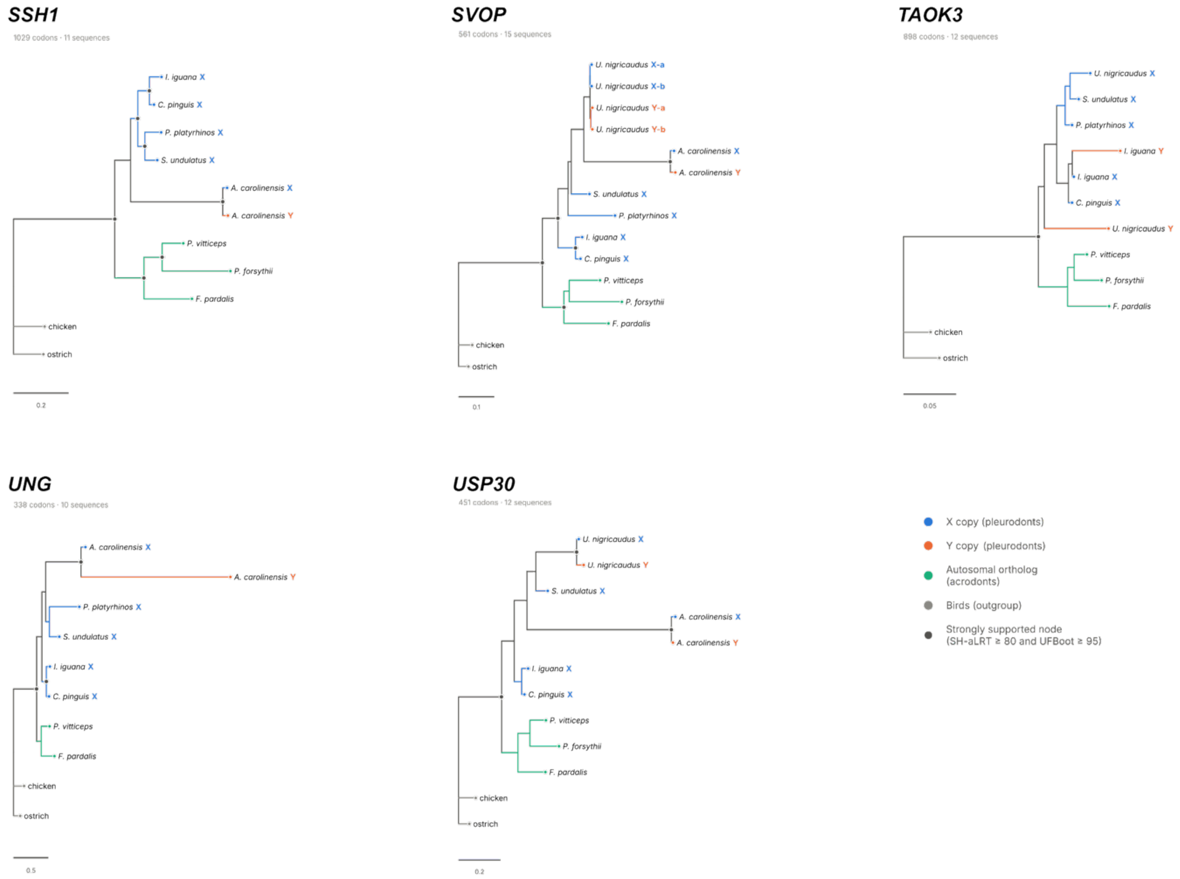


**Figure S8.** Phylogenetic trees of five Y genes.

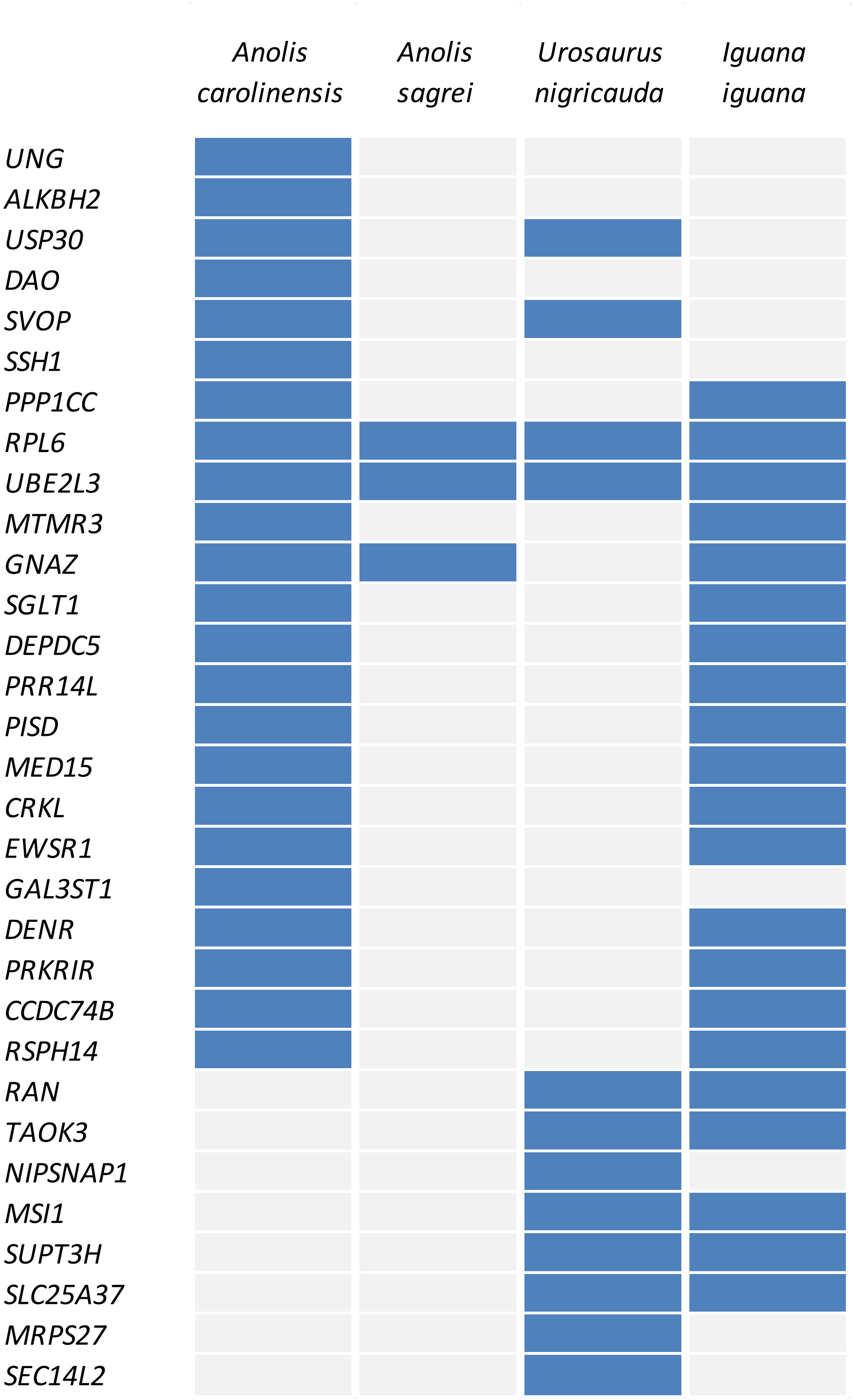


**Figure S9.** Conservation of Y genes across the four species.

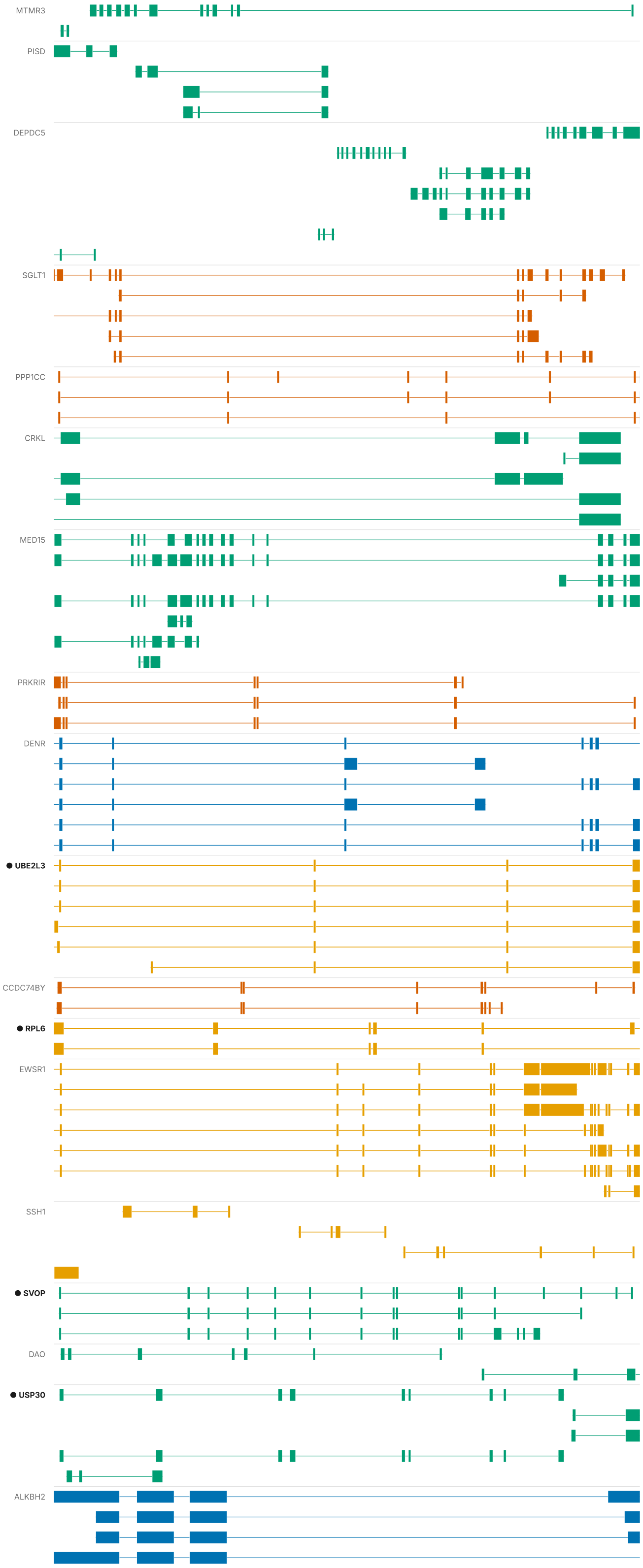


**Figure S10.** Expression patterns of the different isoforms of Y-linked genes.

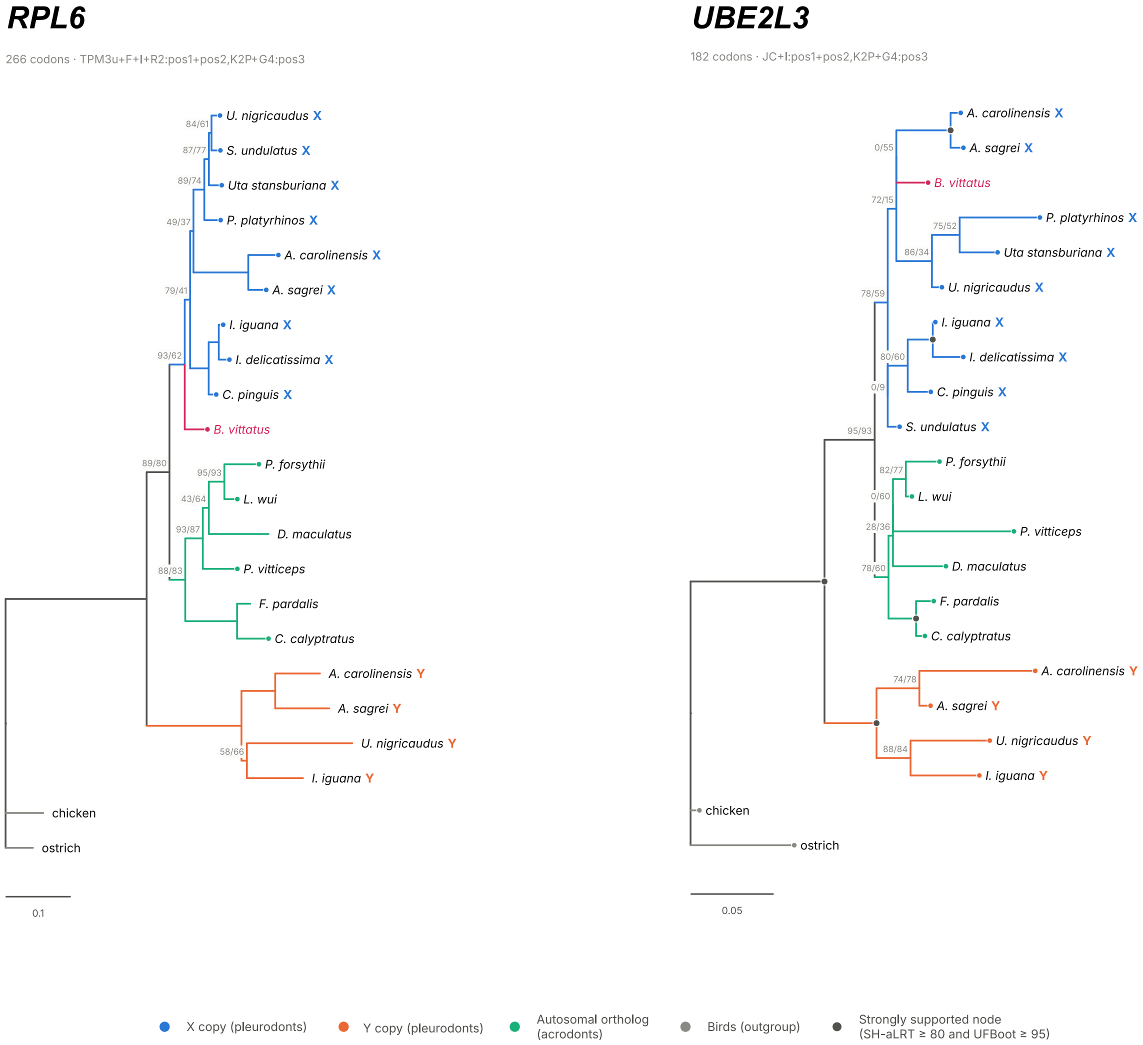


**Figure S11.** Phylogenetic trees for *RPL6* and *UBE2L3* including the sequences of *Basiliscus vittatus* (branch in red). *B. vittatus* is a member of the corytophanids, the only family of pleurodonts that have lost the ancestral XX/XY system.

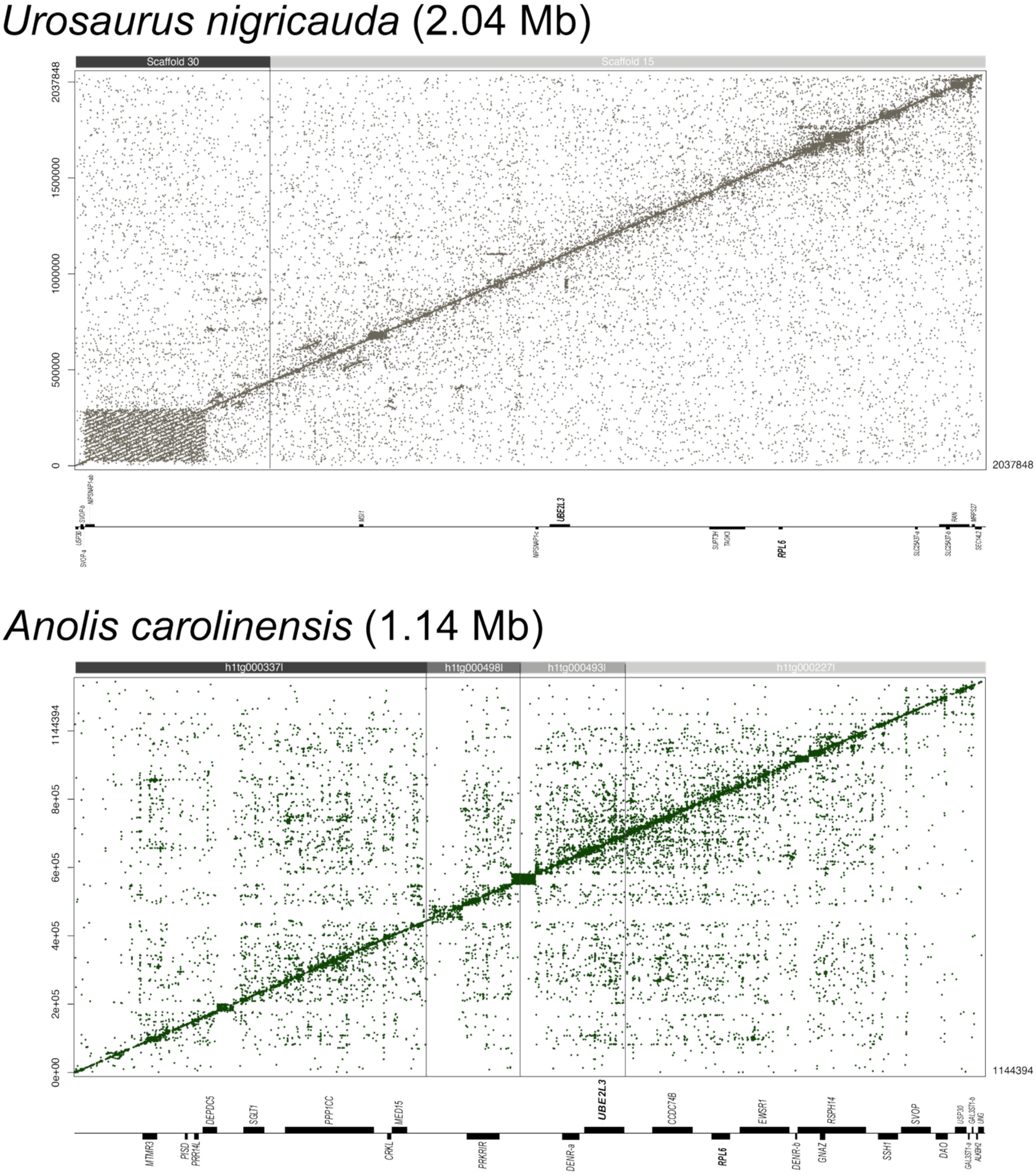


**Figure S12.** Omni-C (*Urosaurus*) and Hi-C (*Anolis*) contacts among the male-specific scaffolds.
